# Centrin-2 Tunes Myosin Biomolecular Condensates in Developing Hair Cell Stereocilia

**DOI:** 10.64898/2026.12.29.776222

**Authors:** Elli I. Hartig, Zane G. Moreland, James B. Heidings, Juan Guan, Basile Tarchini, Jonathan E. Bird

## Abstract

Biomolecular condensates organize diverse cellular functions, yet how they assemble within highly polarized cellular compartments remains poorly understood. Here, we show that the deafness-associated molecular motor myosin-15 (MYO15A) actively drives its own phase separation at the tips of actin-based protrusions, providing a mechanism for condensate assembly within mechanosensory stereocilia of the inner ear. Using live-cell imaging and biochemical reconstitution, we find that motor-dependent tip accumulation concentrates MYO15A above a phase-transition threshold, generating stable gel-like condensates. We identify centrin-2 (CETN2) as a previously unrecognized MYO15A light chain that tunes condensate material properties through a reversible, divalent cation-dependent assembly. In heterologous cells and mouse cochlear hair cells, CETN2 stabilizes MYO15A condensates, whereas disruption of the MYO15A-CETN2 interface impairs condensate organization and causes progressive hearing loss. Our work establishes myosin-powered active protein concentration as a cellular mechanism for condensate assembly and shows that its disruption contributes to hearing loss.

## INTRODUCTION

Biomolecular condensates are critical for organizing and regulating cellular biochemistry (*1*). Through phase separation, nucleic acids and proteins can assemble into membrane-less compartments that concentrate specific reactants, spatially restrict biochemical reactions, and coordinate dynamic cellular processes including signaling and cytoskeletal regulation. Phase separation contributes to many cellular structures, including centrosomes, RNA stress granules, presynaptic densities, and nuclear subdomains, such as the nucleolus (*2–8*). An unresolved question is how condensates form in precise subcellular locations, especially within differentiated and highly polarized cells *in vivo*. Existing models emphasize intrinsic disordered regions (IDRs), along with multivalent and scaffolding interactions, as driving phase separation once a critical saturation concentration is exceeded (*9*). There is emerging evidence, however, that cellular transport processes involving the actin and microtubule cytoskeleton can also catalyze phase separation by concentrating molecules and providing force to enhance intermolecular interactions (*10*, *11*). Whether motor proteins more generally contribute to phase separation and the cellular targeting of condensates is an important biological question.

A striking example of polarized condensate biology is found in inner ear hair cells, which assemble a mechanosensory bundle from individual actin-based stereocilia (*12*). Within each hair bundle, stereocilia heights are precisely graded in rows to create a stepped, “pipe organ”–like architecture. Extracellular tip-links filaments connect each stereocilium to the side of its taller neighbor in the adjacent row, and these filaments gate mechano-electric transduction (MET) channels in response to hair bundle deflection (*13*, *14*). Establishing this architecture requires whirlin (WHRN), epidermal growth factor receptor kinase substrate 8 (EPS8), G-protein signaling modulator 2 (GPSM2), and G-protein alpha i subunits (GNAI) to be concentrated at the tips of growing stereocilia. These proteins are collectively called the elongation complex (EC), as mouse mutants targeting *Whrn*, *Eps8*, *Gpsm2*, or *Gnai2/3*, all share a common developmental phenotype where stereocilia do not elongate to their correct heights (*15–20*). Purified EC proteins undergo liquid-liquid phase separation (LLPS) to form coacervates *in vitro* (*21*, *22*), and EC proteins are highly concentrated within a small volume at the stereocilia tip *in vivo*, where they contribute to the tip density: an electron-dense structure that is hypothesized to regulate actin polymerization during stereocilia development (*23–26*). EC proteins must engage myosin 15 (MYO15A), a barbed-end directed motor, to be concentrated at the stereocilia tip compartment (*16*, *17*, *19*, *27–29*). Disruption of myosin-based trafficking in the mutant *Myo15a shaker 2* mouse blocks EC protein concentration at the stereocilia tip and causes the short stereocilia phenotype similar to other EC mutants (*30*, *31*). Emphasizing the importance of MYO15A and EC protein function in the stereocilia tip density, variants in *MYO15A* (DFNB3), *WHRN* (DFNB31, USH2D), *EPS8* (DFNB102), and *GPSM2* (DFNB82, Chudley McCullough syndrome) all cause clinically relevant forms of human hereditary hearing loss (*15*, *32–38*). The concentration of MYO15A and EC proteins within the spatially restricted stereocilia tip compartment thus provides a system for investigating how active myosin trafficking contributes to condensate biology and sensory function.

Stereocilia elongate by incorporating new actin monomers at filament barbed ends, which are oriented towards the tip (*25*, *39–41*). Two EC proteins are considered to directly regulate this process. EPS8 has actin filament barbed-end capping activity (*42*, *43*), and MYO15A can directly nucleate actin polymers (*44*, *45*) that contribute to a population of short actin filaments present at the stereocilia tip compartment (*46*). Reconstitution studies with truncated, purified proteins have been central to decoding the molecular grammar driving phase separation of EC proteins *in vitro*. LLPS is driven by WHRN, a multivalent PDZ-domain scaffolding protein, that recruits EPS8 and MYO15A as clients into a liquid-like condensate (*21*). Condensates of MYO15A, WHRN, and EPS8 can bundle actin filaments *in vitro*, suggesting they may crosslink and stabilize the actin core at the stereocilia tip density (*21*). Incorporation of GPSM2 and GNAI3 further enhances assembly by lowering the critical concentration required for LLPS and enhancing actin filament crosslinking (*22*). Critically, actin crosslinking is reduced by deafness-causing mutations in *MYO15A* and *GPSM2*, arguing that this activity underlies some forms of hearing loss (*21*, *22*). Other stereocilia compartments have been proposed to utilize a similar scaffold-driven assembly mechanism to form condensates. The PDZ-domain proteins USH1C and USH1G drive LLPS of a MYO7A-containing complex and could form the upper tip-link density (UTLD) in stereocilia (*47*), and WHRN and PDZD7 recruit USH2A and ADGRV1 through LLPS, which could help establish the ankle-link region (*48*). Interestingly, higher concentrations of ADGRV can inhibit LLPS, revealing intrinsic mechanisms for condensate formation and dissolution are likely active in stereocilia (*48*). Whilst the emergent functions of stereocilia condensates remain unclear, these findings establish phase separation as a recurring mechanism of spatial organization within the hair bundle. Though myosin motors are incorporated within stereocilia condensates, whether myosin motors themselves contribute directly to condensate assembly, and how condensates become spatially restricted to discrete hair bundle locations, remains unresolved.

Here, we find that MYO15A actively drives its own condensation by ATP-dependent trafficking along actin filaments, allowing it to reach the tips of actin-based protrusions and self-concentrate above a phase-transition threshold. We show that phase separation depends on centrin-2 (CETN2), an EF-hand calcium-binding protein that binds the MYO15A ATPase domain as an accessory light chain and acts as a cation sensor to induce condensation. In mouse hair cells, CETN2 localizes to the stereocilia tip density with EC proteins and forms a complex with MYO15A. Disruption of CETN2 binding destabilizes MYO15A condensates, alters the composition of the stereocilia tip complex, and causes progressive hearing loss. In conclusion, our work establishes myosin-dependent active concentration as a catalyst for phase separation and the generation of biomolecular condensates in polarized cellular compartments. We also uncover light chain tuning of phase separation as a previously unreported mechanism of myosin regulation.

## RESULTS

### Myosin 15 phase separates in actin-based filopodia protrusions

Filopodia and stereocilia are actin-based protrusions that share a spatially restricted distal tip where molecular nanomotors and actin regulatory proteins concentrate to high local densities. Because hair cells cannot be cultured long-term *in vitro* and lack experimental tractability, we used filopodia as a cellular model to examine whether active concentration of MYO15A at the tip compartment is sufficient to drive phase separation. To this end, we transiently expressed the full-length developmental isoform of mouse MYO15A (isoform 2, MYO15A-2) as an EGFP fusion in HEK293 cells. MYO15A-2 is initially present at the tip of stereocilia in all rows before becoming largely restricted to row 1 tips with other EC proteins (*25*, *30*, *49–51*), whereas a long isoform (MYO15A-1) appears later and is largely restricted to row 2 tips (*49*, *50*). MYO15A-2 strongly accumulated at the tips of actin-based filopodia (Fig. 1A), consistent with its well-documented activity as a barbed-end directed motor (*29*, *30*, *52*). Intriguingly, we additionally observed irregularly shaped MYO15A particles within the cytosol (Fig. 1A, inset) that were distinct from the spherical liquid-like condensates previously reported (*21*).

**Figure 1.**
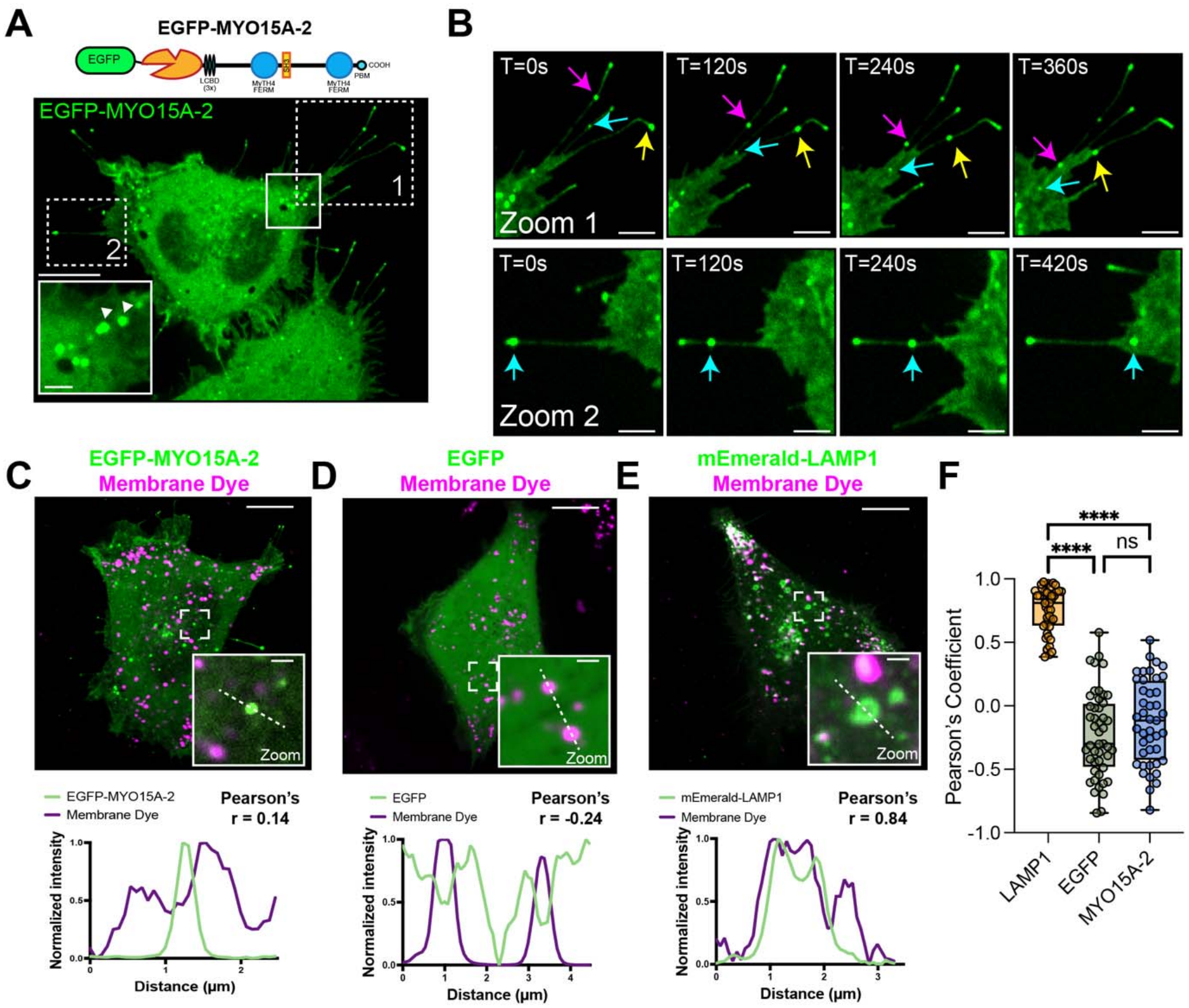
MYO15A forms biomolecular condensates at the distal tip of filopodia. (A) Representative live-cell image of a HEK293 cell transiently expressing EGFP-tagged MYO15A-2. The solid boxed region is magnified to highlight cytosolic granules that accumulate in the cell body (white arrowheads). Dashed boxes indicate regions expanded in B (Zoom 1, 2). **(B)** Time-lapse series of boxed regions from A (Zoom 1, top; Zoom 2, bottom), illustrating retrograde flow of EGFP-MYO15A-2 puncta from filopodial tips toward the cell body. Colored arrows track individual puncta over time. **(C)** Live-cell image of a cell expressing EGFP-MYO15A-2 (green) stained with a membrane dye (magenta). Dashed box indicates zoom region(inset). A normalized fluorescence intensity line scan (bottom) is shown through an EGFP-MYO15A-2 positive particle (dashed line). **(D)** Negative control cell expressing EGFP alone stained with membrane dye. **(E)** Positive control cell expressing the lysosomal marker mEmerald-LAMP1 stained with membrane dye. **(F)** Quantification of Pearson’s correlation coefficients across all conditions (C, D, E). A total of 44 LAMP1-positive vesicles, 43 MYO15A-2 condensates, and 47 regions of diffuse EGFP from n = 3 independent transfections were analyzed (****p < 0.0001, Kruskal-Wallis test). Scale bars, 10 µm (A, C–E), 2 µm (inset in A), 4 µm (Zoom 1 in B), 3 µm (Zoom 2 in B), and 1 µm (Zoom insets in C–E). Data are mean ± SD.

To determine how these cytosolic particles arose, we used time-lapse imaging to track MYO15A-2 trafficking throughout the cell. MYO15A-2 moves towards the distal filopodia tip in small anterograde particles that have yet to be directly visualized (*27*). This is similar to the closely related motor myosin 10 (MYO10), which moves in single molecule-like assemblies towards the distal filopodia tip (*53*). Once accumulated at the filopodia tip, packets of MYO15A-2 separated from the tip and retrogradely flowed back toward the cell body (Fig. 1B). This retrograde flow is powered by treadmilling of actin filaments in filopodia and is a feature previously reported with MYO15A-2, and other MyTH4-FERM myosin motors, including MYO10 and MYO7A (*27*, *54*, *55*). Retrogradely trafficked MYO15A-2 particles reached the base of filopodia and were ejected into the cytosol, where they accumulated and persisted (Fig. 1B). These data demonstrate that the MYO15A-2 cytosolic particles originate from filopodia and suggest that MYO15A-2 can transform into a condensed phase at the filopodia tip that stably persists in the cell. To further probe cytosolic MYO15A-2 particles, we used a lipophilic dye to label intracellular membranes. MYO15A-2 particles showed little spatial correlation with the lipophilic membrane dye (Fig. 1C), with line scans through a particle having a Pearson’s coefficient comparable to an EGFP negative control (Fig. 1D, F). As a positive control, LAMP1-labeled lysosomes showed strong colocalization with membrane signal (Fig. 1E, F). These data indicate that cytosolic MYO15A-2 particles are not membrane-associated or targeted to a cellular degradation pathway. We conclude that MYO15A-2 phase separates within the spatially restricted filopodia tip compartment, and that condensates formed at the tip are subsequently released into the cytosol via retrograde actin flow.

### Phase separation requires active, ATPase-dependent concentration of myosin 15 at the filopodia tip

Certain proteins form biomolecular condensates when their concentration exceeds a saturation threshold, above which multivalent low-affinity interactions can drive separation into dilute and dense phases. We hypothesized that ATP-dependent motility could actively concentrate MYO15A-2 within the restricted volume of the filopodia tip and generate the conditions necessary for phase separation. To test this, we compared tip localization and cytosolic condensate abundance in HEK293 cells expressing wild-type MYO15A-2 versus the *shaker 2* variant (p.C1779Y) that abolishes ATPase activity and prevents motor-driven trafficking (*27*, *44*, *45*). Wild-type MYO15A-2 accumulated robustly at filopodia tips in fixed cells (Fig. 2A), whereas the *shaker 2* variant exhibited significantly reduced tip localization (Fig. 2B, C). To avoid fixation-induced artifacts that can interfere with phase separation, condensate counts were derived exclusively from live-cell imaging data (*56*). Consistent with our hypothesis, wild-type MYO15A-2 abundantly formed cytosolic condensates (Fig. 2D), whereas cells expressing the *shaker 2* mutant produced minimal condensates, despite the protein being diffusely present throughout the cytosol (Fig. 2E, F) and cells still forming filopodia (Fig. 2B). To test for any systematic differences in the overexpression of wild-type and *shaker 2* mutant MYO15A-2 that might influence the extent of phase separation, we calculated the volume integral of EGFP fluorescence for each cell analyzed (Fig. 2G). There was no statistically significant difference between groups, indicating that differences in MYO15A-2 protein expression were unlikely to explain the discrepancy in condensate production. We conclude that phase separation depends upon the ATPase-dependent active transport of MYO15A-2, which enables the protein to reach a sufficient concentration at the filopodia tips.

**Figure 2.**
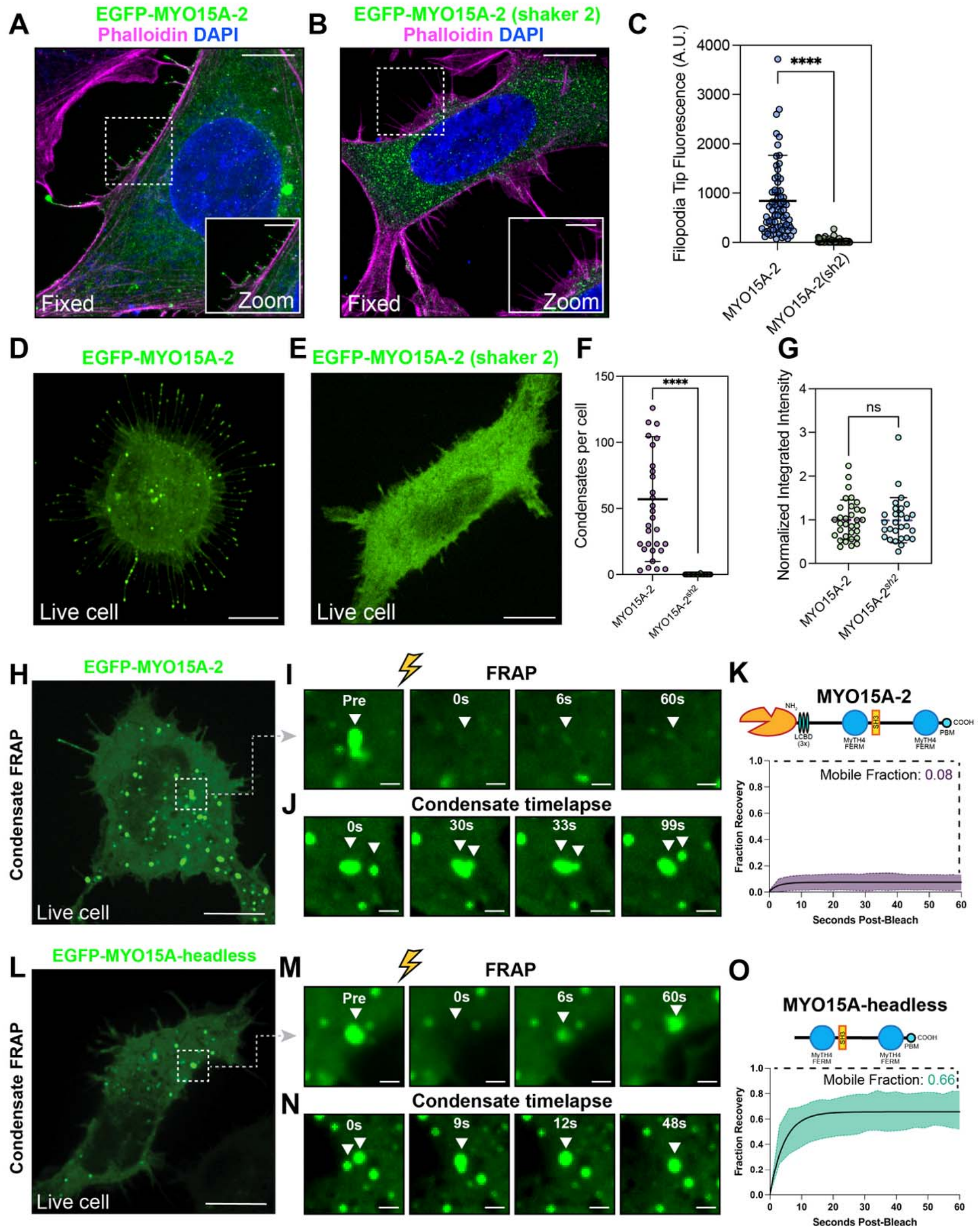
Active concentration of MYO15A-2 drives phase separation. **(A, B)** Fixed HEK293 cells expressing wild-type EGFP-MYO15A-2 (A) or the motor-dead *shaker 2* mutant (B) were labeled with phalloidin (magenta) and DAPI (blue). Zoom insets show magnified filopodia. **(C)** Quantification of EGFP fluorescence intensity at filopodia tips (119 wild-type and 132 *shaker 2* filopodia from n = 3 independent transfections per construct, ****p < 0.0001, Mann–Whitney U test). **(D, E)** Live-cell images of HEK293 cells expressing wild-type (D) or *shaker 2* mutant (E). **(F)** Quantification of cytosolic condensates from volumetric z-stacks (31 wild-type and 31 *shaker 2* cells from n = 3 independent transfections per construct, ****p < 0.0001, Mann–Whitney U test). **(G)** Normalized integrated EGFP fluorescence levels in cells expressing wild-type or the *shaker 2* mutant. **(H–O)** Analysis of condensate dynamics in HEK293 cells expressing EGFP-MYO15A-2 (H–K) or EGFP-MYO15A-headless (L–O). (**I**, **M**) FRAP of condensates within the boxed regions in (H) and (L), respectively. Photobleaching was performed just before t = 0 seconds. (**J**, **N**) Timelapse imaging of condensate coalescence dynamics. Condensates formed of MYO15A-headless underwent fusion. Arrowheads track condensates of interest. (**K, O**) Fluorescence recovery of EGFP-MYO15A-2 condensates (37 condensates) and EGFP-MYO15A-headless (25 condensates) from n = 4 independent transfections per construct. Scale bars, 10 µm (A, B, D, E, H, L), 5 µm (zoom insets), 1 µm (I, J, M, N). Data are mean ± SD.

### Myosin 15 condensates have tunable material properties

The phase separation of MYO15A-2 into irregularly shaped condensates was distinct from the spherical condensates of the truncated tail domain (MYO15A-headless) that have been reported to form via LLPS (*21*, *22*). We hypothesized that differences between these physiologically relevant isoforms could generate condensates with distinct material properties. To explore this, we performed fluorescence recovery after photobleaching (FRAP) analyses on condensates in HEK293 cells expressing EGFP-tagged MYO15A-2 or the truncated MYO15A-headless isoform. Cytosolic condensates formed from MYO15A-2 showed minimal fluorescence recovery after bleaching (Fig. 2H, I), with an average mobile fraction of 0.076 (95% CI, 0.075-0.077; Fig. 2K). Consistent with being gel-like, MYO15A-2 condensates were irregularly shaped and rarely engaged in fusion (Fig. 2J). In contrast, condensates formed by MYO15A-headless displayed rapid and extensive recovery (Fig. 2L, M) with an average mobile fraction of 0.66 (95% CI, 0.64-0.67; Fig. 2O). In addition to their higher mobility, MYO15A-headless condensates were qualitatively more spherical and often fused during time-lapse imaging (Fig. 2N), as previously reported (*21*). We did not observe MYO15A-headless accumulating within filopodia (Fig. 2L), confirming that these liquid-like condensates formed directly in the cytosol. We conclude that the properties of MYO15A condensates can be tuned between liquid and gel-like states and utilize different assembly mechanisms. Uniquely, the gel-like condensates formed by MYO15A-2 require ATPase-dependent active concentration within filopodia.

### Myosin 15 binds to centrin-2, a centrosomal protein that phase separates

The differing properties of cellular condensates formed from MYO15A-2 versus MYO15A-headless led us to hypothesize that the shift toward a more solid-like material state is attributable to the motor and lever arm domains unique to MYO15A-2. We focused on the lever-arm domain that amplifies conformational changes generated within the ATPase domain and is stabilized by binding to light-chain proteins (*57*). Prototypical light chains have EF-hand domains and share a similar structure with calmodulin (CALM1) that binds to IQ motifs within the lever arm of many members of the myosin superfamily (*58*). MYO15A’s lever arm is formed by two consensus IQ domains that bind to a combination of CALM1 and the essential (ELC, MYL6) and regulatory (RLC, MYL12B) light chains (Fig. 3A) (*29*). A third IQ-like domain (IQ3) is predicted with low confidence; however, this region does not bind experimentally to CALM1, MYL6, or MYL12B (*29*).

**Figure 3.**
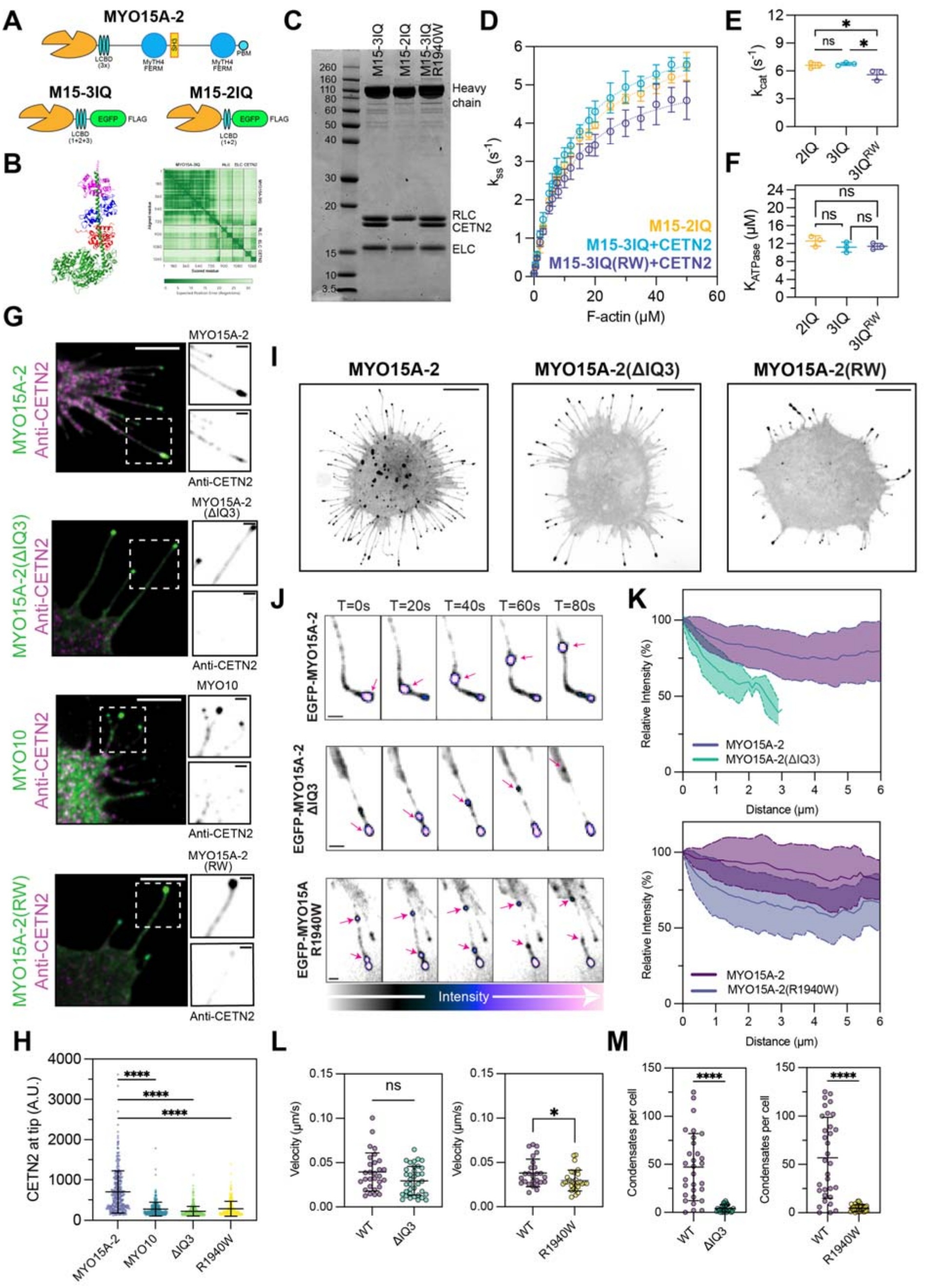
Centrin-2 binds to MYO15A and stabilizes condensates. (**A**) Full-length MYO15A isoform 2 (MYO15A-2) and the truncated minimal motor domains purified for biochemical assays (M15-2IQ, M15-3IQ, M15-3IQ R1940W). (**B**) AlphaFold 3 structural prediction of the M15-3IQ heavy chain (green) bound to RLC (red), ELC (blue), and CETN2 (magenta). Predicted Aligned Error (PAE) plot of AF3 model in B. (**C**) Representative SDS-PAGE gel of purified motor domains affinity captured from Sf9 insect cells expressing ELC, RLC, and CETN2. Proteins were polished using sequential IEX and SEC chromatography. (**D**) Actin-activated, steady-state ATPase kinetics of purified motor domains, measured using an NADH-coupled assay at 20 °C. (**E**, **F**) Comparison of the catalytic rate constant (*k_cat_*) (E) and apparent affinity for actin (*K*_ATPase)_ (F) between motor domains (N = 3 independent experiments, from 2 independent protein preparations; one-way ANOVA, * p < 0.05). **(G)** Representative confocal images of HEK293 cells expressing EGFP-MYO15A-2 (green) and antibody labeled for endogenous CETN2 (magenta). EGFP-MYO10 is expressed as a negative control. **(H)** Quantification of anti-CETN2 intensity at individual filopodia tips using matched imaging acquisition conditions (n = 318, 313, 452, and 299 filopodia, respectively, from 3 independent transfections per condition; **** p < 0.0001 Kruskal–Wallis test with Dunn’s multiple comparisons). **(I)** Representative live-cell images of HEK293 cells expressing EGFP-tagged MYO15A-2, MYO15A-2(ΔIQ3), or MYO15A-2(R1940W). **(J)** Time-lapse imaging of HEK293 filopodia. MYO15A-2 condensates were trafficked to the cell body by actin-based retrograde flow, whereas CETN2 binding mutants dissolved during transit. **(K)** Quantification of individual condensate intensities tracked during retrograde flow along filopodia, normalized to their initial intensity upon detachment from the tip (tip = 0 µm). **(L)** Retrograde flow velocity of condensates (* p < 0.05, Mann–Whitney U test). **(M)** Quantification of EGFP-positive condensates per cell (30 wild-type and 30 ΔIQ3 cells; 32 wild-type and 32 R1940W cells, from n = 3 independent transfections per construct; **** p < 0.0001, Mann–Whitney U test). Scale bars, 10 µm (G, I), 1 µm (G insets, K). Data are mean ± SD.

Using AlphaFold 3 (AF3), we screened for additional candidate light chain-like proteins that could bind to the MYO15A lever arm. Of particular interest was centrin-2 (CETN2), as members of the centrin family have been reported to phase separate *in vitro* (*59–61*). CETN2 is a component of the centrosome and contains four calcium binding EF-hands that form a dumbbell configuration, similar to CALM1 (*62–64*). AF3 calculated a predicted structure (pTM = 0.58, ipTM = 0.55) with the two lobes of CETN2 wrapped around the third IQ-like domain of MYO15A (Fig. 3B). Our confidence in the AF3 prediction was raised by the correct assignment of MYL12B and MYL6 light chains to IQ1 and IQ2, respectively (Fig. 3B), as previously determined experimentally (*29*). To verify that CETN2 associates with MYO15A, we expressed the recombinant ATPase domain of mouse MYO15A, truncated after the third IQ-like domain (M15-3IQ) using baculovirus and the *Sf*9 insect cell system (Fig. 3A). Light chains known to bind MYO15A at IQ1 (MYL12B) and IQ2 (MYL6) were co-expressed with CETN2 as a candidate light chain. The M15-3IQ complex was affinity purified via a C-terminal FLAG tag, followed by ion-exchange and size-exclusion chromatography. Three low molecular weight (15 – 20 kDa) species co-purified with M15-3IQ by SDS-PAGE (Fig. 3C), and we confirmed their identity as MYL6, MYL12B and CETN2 using LC-MS/MS. We generated a further truncation after the second IQ domain (M15-2IQ) co-expressed with MYL12B, MYL6, and CETN2 that co-purified with MYL6 and MYL12B only (Fig. 3C). These experiments confirm that CETN2 binds directly and specifically to the 3^rd^ IQ-like domain (IQ3) within the lever arm of MYO15A.

Light chain binding can regulate motor behaviors across the myosin superfamily (*58*). To test whether CETN2 has a similar role, we measured steady-state actin-activated ATPase activity using an enzyme-coupled NADH assay under saturating ATP conditions. We compared the activity of purified M15-3IQ bound to RLC/ELC/CETN2, with M15-2IQ bound to RLC/ELC, referred to hereafter as M15-3IQ and M15-2IQ, respectively. We found no statistically significant difference in maximum catalytic rate (*k*_cat_), or apparent affinity for actin (*K*_ATPase_) between M15-3IQ and M15-2IQ (Fig. 3D-F). ATPase assays were repeated in the presence of 1 mM free Ca^2+^, and no significant difference was detected between M15-3IQ and M15-2IQ (Fig. S1). These data demonstrate that whilst CETN2 binds MYO15A as a light chain, it does not directly regulate MYO15A ATPase activity.

### Centrin-2 forms a complex with myosin 15 in filopodia

To explore how CETN2 might influence the material states of MYO15A in the cell, we examined its distribution in HEK293 cells. CETN2 is endogenously expressed in HEK293 cells (*65*), and we hypothesized that it could traffic into filopodia given its direct interaction with MYO15A *in vitro*. To test this, endogenous CETN2 was detected using immunofluorescence (IF) in cells transiently overexpressing EGFP-tagged MYO15A-2. CETN2 was detected at the tips of filopodia, where it co-accumulated with MYO15A-2 (Fig. 3G). Quantitative analysis confirmed that CETN2 levels at the distal tip were significantly elevated in cells expressing MYO15A-2, compared with cells expressing MYO10, a related MyTH4-FERM myosin that similarly traffics and accumulates at filopodia tips (Fig. 3G,H). These data show that CETN2 is not normally concentrated in filopodia but can be specifically targeted to filopodia tips by MYO15A-2.

To selectively disrupt CETN2 binding, we generated MYO15A-2 with an in-frame deletion of the third IQ-like domain (ΔIQ3) and putative binding site. Despite a truncation within the lever arm, MYO15A-2(ΔIQ3) was motile and concentrated at filopodia tips; however, recruitment of CETN2 to filopodia tips was significantly reduced, demonstrating that the IQ3 domain was necessary to bind CETN2 (Fig. 3G,H). A human variant in the IQ3 domain (NM_016239.4:c.5866C>T, p.Arg1956Trp) was reported as a variant of unknown significance in an individual with DFNB3 hearing loss (ClinVar: VCV000164532.30) (*66*). As a more selective perturbation of the CETN2 binding interface, we introduced the orthologous substitution (R1940W) at this conserved residue in mouse MYO15A-2. In HEK293 cells, however, endogenous CETN2 was significantly reduced at filopodia tips in cells expressing the MYO15A-2(R1940W) variant relative to wild-type MYO15A-2 (Fig. 3G,H), even though the mutant myosin still trafficked robustly to filopodia tips (Fig. 3G). We hypothesized that CETN2 had a reduced binding affinity to the MYO15A-2(R1940W) variant, and we repeated the same set of experiments with overexpression of mCherry-tagged CETN2. As with endogenous CENT2, the filopodia tip intensity of mCherry-CETN2 was significantly reduced in MYO15A-2(ΔIQ3), MYO15A-2(R1940W), and MYO10-expressing cells compared with wild-type MYO15A-2 (Fig. S2). Whilst CETN2 did not associate stably with MYO15A-2(R1940W) in cells, CETN2 did bind to M15-3IQ(R1940W) when co-purified at high concentrations from Sf9 cells (Fig. 3C), consistent with an altered binding affinity. We conclude that CETN2 binds to the IQ3 domain of MYO15A-2 in cells, and that a deafness-associated pathological variant can disrupt this interaction. Furthermore, CETN2 is not required for MYO15A-2 based motility along filopodia.

### Centrin-2 is required to stabilize myosin 15 condensates in filopodia

Centrin proteins are evolutionarily conserved from yeast to mammals and can be induced to phase separate *in vitro* by binding to divalent cations (*59–61*). Given that CETN2 co-accumulated with MYO15A-2 at the site of phase separation in filopodia, we hypothesized that CETN2 could modify the material properties of MYO15A-2 condensates. To investigate this, we used time-lapse confocal imaging of HEK293 cells expressing either EGFP-tagged MYO15A-2 or the CETN2-binding site mutants, MYO15A-2(ΔIQ3) and MYO15A-2(R1940W) (Fig. 3I). We used TrackMate to quantify condensate position and intensity during retrograde filopodia transit (*67*). In cells expressing wild-type protein, MYO15A-2 accumulated at filopodia tips and condensates separated from the tip and moved retrogradely, frequently reaching the cell body intact (Fig. 3J). However, in striking contrast to wild-type, MYO15A-2(ΔIQ3) condensates progressively lost fluorescence intensity as they moved retrogradely and frequently dissolved before reaching the cell body (Fig. 3J,K). Condensates formed by MYO15A-2(R1940W) displayed an intermediate phenotype; although a substantial fraction dissolved during retrograde transport, some condensates reached the cytosol intact (Fig. 3J,K). Condensate dissolution was not a bleaching phenomenon, as wild-type MYO15A-2 particles transited the filopodia shaft with minimal signal reduction in experiments where imaging conditions were matched between constructs (Fig. 3K). Retrograde condensate velocities for wild-type MYO15A-2 (Fig. 3L) were similar to the ∼30 nm·s^-1^ reported for treadmilling actin filaments in filopodia, indicating they were likely propelled by their association with actin (*68*). Retrograde velocities for MYO15A-2(ΔIQ3) and MYO15A-2(R1940W) trended slower in comparison to wild-type, but this was not statistically significant for MYO15A-2(ΔIQ3) (Fig. 3L).

Due to the reduced stability of CETN2-binding mutants during retrograde transit, we reasoned that MYO15A-2 condensates would not accumulate in the cytoplasm. We captured 3D confocal volumes and counted the total number of condensates detected in the cytoplasm of HEK293 cells. Condensates were rarely observed in cells expressing either MYO15A-2(ΔIQ3) or MYO15A-2(R1940W), in striking contrast with cells expressing wild-type MYO15A-2 (Fig. 3M). This phenotype was similar to cells expressing the motor-inactive MYO15A-2 *shaker 2* variant, which also did not generate condensates (Fig. 2E). Production is thus a function of motor driven concentration by MYO15A-2 and condensate stabilization by CETN2. Our results further indicate that both aspects of production are disrupted by pathological mutations in MYO15A associated with hearing loss (*31*, *66*).

### Centrin-2 requires myosin 15 to localize at stereocilia tips in hair cells

In the cochlea, MYO15A-2 is uniquely expressed by hair cells (*69*) and selectively delivers WHRN, EPS8, GPSM2, and GNAI to the tips of row 1 stereocilia to establish their tallest identity, thereby generating the asymmetric staircase-like architecture of the hair bundle (*16*, *17*, *19*, *27*, *49*). To investigate how CETN2 might influence MYO15A-2 and auditory function, we first examined its distribution in cochlear hair cells. In P0 to P6 cochleae from *Egfp-Cetn2* transgenic mice, EGFP-CETN2 was associated with the centrioles as previously reported (*70*), but was also detected at the tips of stereocilia in row 1 (Fig. 4A-C). To exclude an artifact linked to transgene overexpression or the N-terminal EGFP reporter, we immunolabeled endogenous CETN2 and detected a similar enrichment at the tip compartment in *Egfp-Cetn2* (Fig. 4A) and wild-type cochleae (Fig. 4B). We next compared the distribution of CETN2 with members of the EC. EGFP-CETN2 was present at stereocilia tips in all rows in immature hair cells (E17.5 mid-cochlea, Fig. S3A; P0 apex, Fig. 4C), before becoming largely restricted to row 1 (P0 base, Fig. S3B). This pattern matches the developmental refinement of MYO15A and EPS8 (*19*, *50*). In contrast, GNAI3 was already confined to row 1 tips in immature bundles (Fig. 4C), as reported for the GPSM2-GNAI module (*18*, *19*). Accordingly, colocalization analysis in P0 apical hair bundles showed that EGFP-CETN2 had a greater fraction of overlap with MYO15A than with GNAI3 (Fig. 4D). In mature hair cells at P23, EGFP-CETN2 remained at row 1 tips and colocalized with MYO15A and the other EC members GNAI3, WHRN, EPS8, and GPSM2 (Fig. 4E, Fig. S3C), which are required for stereocilia maintenance (*51*, *71*).

**Figure 4.**
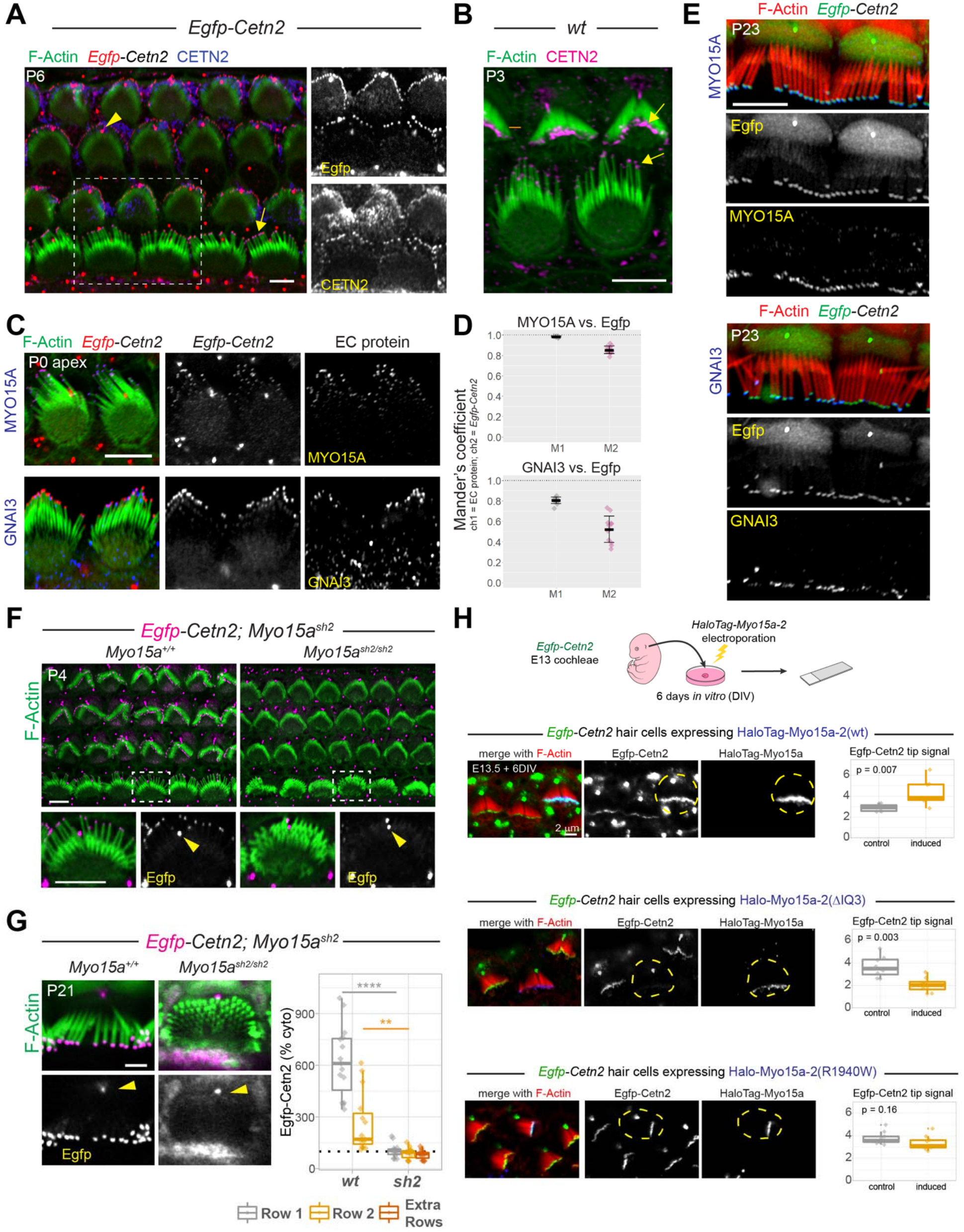
MYO15A concentrates centrin-2 at the stereocilia tip compartment. **(A)** Confocal image of a P6 hemizygous *Egfp-Cetn2* transgenic cochlea. Individual channel views (inset) show co-localization of the exogenous Egfp-Cent2 fusion protein and CETN2 immunolabeling at the tips of the tallest stereocilia in row 1 (arrows). The centrioles are also labeled, as reported previously (arrowheads). **(B)** Immunolabeling of endogenous CETN2 shows the same enrichment pattern in wild-type cochlear hair cells at P3. **(C)** Co-labeling of EGFP-CETN2 and MYO15A (top) or GNAI3 (bottom) at the P0 cochlear apex in IHCs (see Fig. S3B for colocalization with MYO15A at the cochlear mid-base). **(D)** Mander’s co-localization analysis for MYO15A / EGFP-CETN2 (top) and GNAI3 / EGFP-CETN2 (bottom) measured in P0 IHCs. M1: fraction of EC protein (channel 1) intensity located in pixels where EGFP-CETN2 (channel 2) is positive. M2: fraction of EGFP-CETN2 intensity located in pixels where EC protein is positive. EGFP-CETN2, like MYO15A, is enriched at tips in all rows while GNAI3 is restricted to row 1 in immature hair cells, resulting in a lower M2 coefficient. Points represent individual IHCs (n= 12 cells from N = 2 animals). Bars represent mean ± SD. **(E)** Co-labeling of MYO15A (top) or GNAI3 (bottom) with EGFP-CETN2 in P23 IHCs. All proteins are colocalized at the tip of row 1 stereocilia in mature hair cells. **(F-G)** EGFP-CETN2 localization in motor-dead *Myo15a-shaker 2* mutants at P4 (F) and at P21 (G). Signal is largely missing at stereocilia tips but intact at centrioles (arrowheads) in mutants. G: Signal at tips as percentage of cytoplasmic signal per row and genotype. N= 15 IHCs (average of 5 stereocilia per row from N = 3 animals per genotype). Points represent individual IHCs and boxplots indicate median, first and third quartiles, minimum and maximum. **(H)** Cochleae from *Egfp-Cetn2* mice were electroporated at E13.5 with HaloTag-Myo15a-2 plasmid DNA (WT, top; ΔIQ3, middle; R1940W, bottom) and cultured as explants for 6 days. Representative images and quantification of EGFP-CETN2 at stereocilia tips in electroporated (HaloTag +ve; induced) and neighboring unelectroporated (HaloTag -ve; control) hair cells. WT HaloTag-Myo15a increased EGFP-CETN2 at tips, ΔIQ3 depleted it presumably by outcompeting endogenous MYO15A, and R1940W had no significant effect indicating reduced affinity for CENT2 compared to WT. Points represent individual HCs (pooled IHCs and OHCs) and boxplots indicate median, first and third quartiles, minimum and maximum. Y axis shows the ratio of tip over cuticular plate signal. N = 7 - 9 hair cells from N = 2 - 3 explants representing 1 - 2 independent electroporation experiments per condition. (G and H): p-values were calculated using a Welch’s t-test with FDR (Benjamini-Hochberg) correction for multiple comparisons (G). **** p < 0.0001. A.U., arbitrary unit. Scale bars: 5 µm (A-C, E-F), 2 µm (G-H).

We next examined cochlear hair cells from *Myo15a (shaker 2)* mice to test whether CETN2 required ATP-dependent trafficking by MYO15A to accumulate at stereocilia tips, as do other members of the EC. Although stereocilia are short in *Myo15a^sh2/sh2^* hair cells, their tips remain identifiable, and EGFP-CETN2 signals there were largely absent in both developing (P4) and mature (P21) hair cells compared to littermate controls (Fig. 4F,G). This demonstrates that active trafficking by MYO15A is necessary to establish the stereocilia distribution of CETN2 *in vivo*. In *Whrn* whirler (*Whrn^wi^*) hair cells, where MYO15A still localizes at tips at reduced levels (*16*, *27*), EGFP-CETN2 was severely reduced yet detectable, and distributed equally across all stereocilia rows at both P4 and P21, rather than showing enrichment at row 1 as in controls (Fig. S3D, E). CETN2 tip enrichment therefore tracks with MYO15A-2 in neonatal hair cells, and with MYO15A-3 in postnatal hair cells as they mature and switch isoforms (*51*). We conclude that CETN2 is functionally integrated with MYO15A-2, MYO15A-3 and EC proteins in developing and mature stereocilia.

To test whether the MYO15A IQ3 domain mediates MYO15A-CETN2 interaction in hair cells, as in HEK293 cells (Fig. 3), we used *Egfp-Cetn2* transgenic cochleae to express HaloTag-MYO15A-2 or the CETN2-binding site mutants HaloTag-MYO15A-2(ΔIQ3) and HaloTag-MYO15A-2(R1940W) in hair cells. Cochleae were electroporated at embryonic day 13 (E13) and cultured for 6 days *in vitro* to allow hair bundles to develop (Fig. 4H). As in filopodia, all MYO15A variants trafficked to tips, establishing that the IQ3 domain is not required for MYO15A motility in stereocilia. Expression of wild-type MYO15A-2 significantly increased EGFP-CETN2 enrichment at stereocilia tips relative to neighboring non-expressing hair cells (Fig. 4H, top row), confirming that MYO15A targets CETN2 to the tip compartment. In contrast, expression of the MYO15A-2(ΔIQ3) mutant significantly reduced CETN2 tip enrichment below that of non-expressing, neighboring hair cells (Fig. 4H, middle row), consistent with overexpressed MYO15A-2(ΔIQ3) displacing endogenous MYO15A-2 from tips while itself failing to bind CETN2. Expression of MYO15A-2(R1940W) left EGFP-CETN2 tip labeling close to the level of non-expressing neighbors (Fig. 4H), an intermediate outcome between the ΔIQ3 and wild-type proteins. R1940W therefore retains partial CETN2 binding, as observed at high concentrations with purified protein *in vitro* (Fig. 3C), sufficient to maintain but not to increase CETN2 at stereocilia tips. Overall, we conclude that CETN2 is targeted to the tallest row 1 stereocilia via its specific interaction with the IQ3 domain of MYO15A-2, and that the IQ3-targeted point mutation R1940W leads to lower binding affinity.

### Centrin-2 is required for normal auditory function

To assess a potential role for CETN2 in auditory function, we generated a mouse strain carrying a constitutive deletion of *Cetn2* exons 2-4 (*Cetn2^del^*)*. Cetn2* is located on the X chromosome, so that heterozygous females are mosaic mutants and hemizygous males are complete knockouts. In *Cetn2^del^*^/+^ females, CETN2 immunolabeling was absent in about 50% of hair cells as expected from X-inactivation (Fig. S4A), confirming the specificity of the knockout allele and the antibody. Because *Cetn2* deletion caused a high incidence of hydrocephalus in the original C57BL/6J background (*72*), we outcrossed *Cetn2^del^* mice to BALBc/J, an inbred strain less prone to this condition. We generated hemizygous *Cetn2^del/Y^* males and homozygous Cetn2*^del/del^* females and measured Auditory Brainstem Response (ABR) thresholds at 4 to 5-weeks of age. Because sex was a significant source of variance, males and female pedigree mates, both on the BALBc/J mixed background, were analyzed separately. Mutants of both sexes had significantly elevated thresholds in response to pure-tone stimuli compared to littermate controls (Fig. 5A). These deficits were more significant in females, with elevated thresholds across 8 to 40 kHz, whereas males reached significance only at 8 kHz.

**Figure 5.**
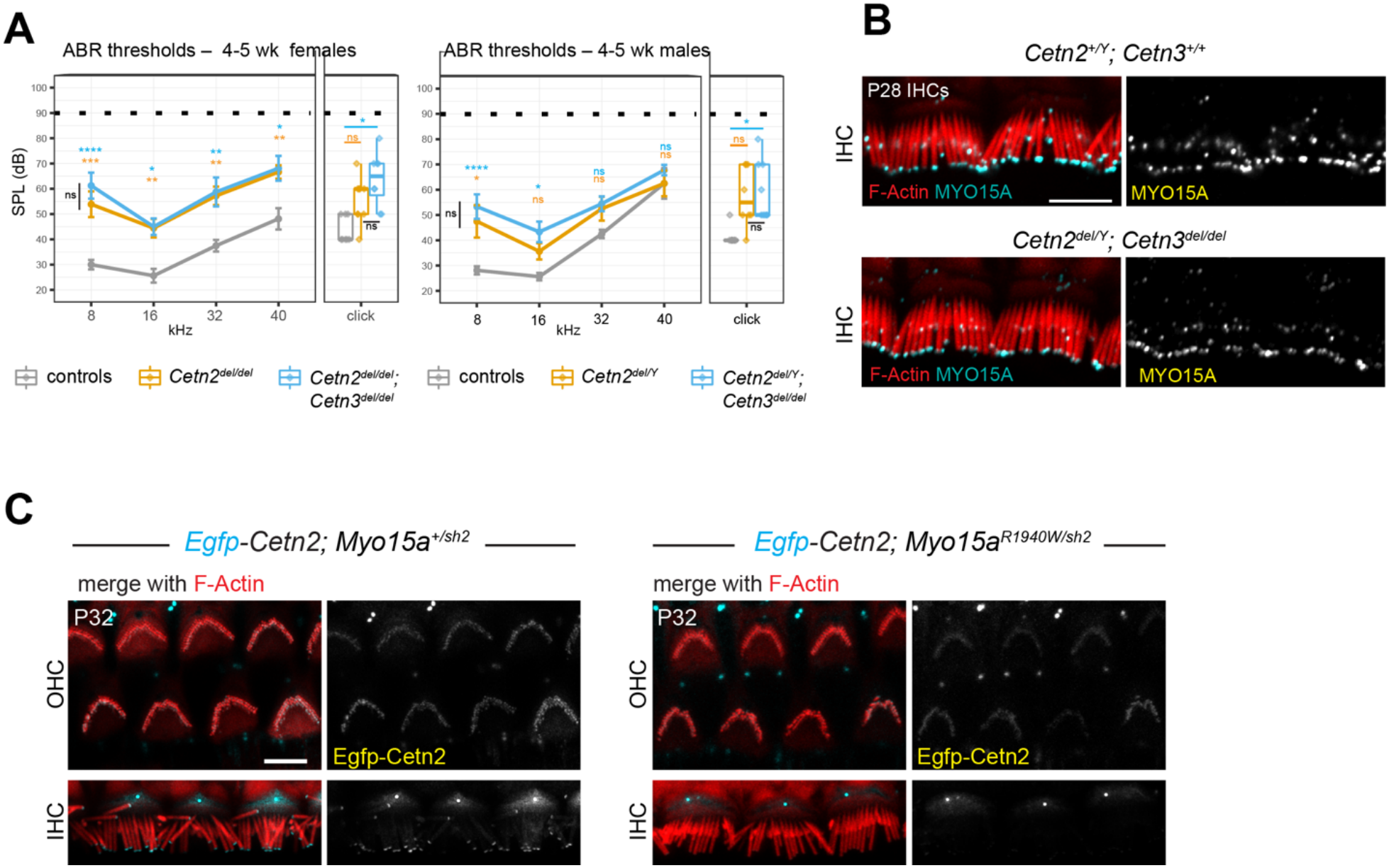
CETN2 is required for normal hearing and depends on the MYO15A IQ3 binding interface for stereocilia tip localization. **(A)** ABR thresholds from 4 - 5 weeks old mice measured from 8, 16, 32, and 40 kHz pure tones and broadband “click” stimuli for *Cetn2^del^* single mutants (orange), *Cetn2^del^; Cetn3^del^* double mutants (blue), and littermate controls with at least one wt allele each for *Cetn2* and *Cetn3* (grey). Results are analyzed separately for females (left) and males (right) due to an interaction effect between sex and genotype as assessed by three-way ANOVA. ABR thresholds are elevated in single as well as dual mutants compared to controls, more so in females, but single and double mutants do not show markedly different thresholds. N= 8-9 animals per condition for each sex. *Cetn2^del^* single mutants were either wild-type or heterozygous for *Cetn3^del^. Cetn2^del^* single mutants, *Cetn2^del^; Cetn3^del^* double mutants, and controls were in a C57BL/6J x BALBc/J mixed background for both sexes. Line graphs represent mean ± SE. p-values were calculated by Tukey’s HSD test following significant two-way ANOVA. *** p< 0.001, ** p< 0.01, * p < 0.05, ^ns^ (not significant) p > 0.05 or p value indicated. **(B)** MYO15A immunolabeling in P28 IHCs from a male *Cetn2^del^; Cetn3^del^* double mutant (bottom) and control littermate (top). Stereocilia height, hair bundle patterning and MYO15A localization appear grossly normal in double mutants. **(C)** Egfp-Cetn2 localization in *Egfp-Cetn2; Myo15a^R1940W/sh2^* OHCs and IHCs (right) compared to control littermates (left) at P32. Egfp-Cetn2 is reduced (OHCs, top) or absent (IHCs, bottom) at stereocilia tips in compound *R1940W/sh2* mutants. Scale bars, 5 μm.

The moderate hearing-loss phenotype of *Cetn2^del^* mice prompted us to investigate whether other centrin paralogs might be present and compensating for CETN2 loss in hair cells. Analysis of RNAseq datasets on the gEAR platform (*73*, *74*) suggested that neonatal hair cells additionally express *Cetn3*, and CETN3 protein could be detected in P4 hair cells using immunofluorescence (Fig. S4B). We therefore generated a mouse strain carrying a constitutive deletion of *Cetn3* exon 3 on chromosome 13 and confirmed loss of CETN3 immunostaining signal in hair cells (Fig. S4B). To test a possible redundancy in centrin function, we crossed strains to produce a double *Cetn2; Cetn3* inactivation. Double mutants had elevated ABR thresholds, and in males these now reached significance at 8 and 16 kHz, a slightly broader deficit than in *Cetn2* single-mutant males. Response to broadband click stimuli, which was unaffected in single mutants of either sex, were modestly elevated in double mutants. Overall, however, hearing loss in double mutants was not markedly worse than in *Cetn2* single-knockout littermates of the same sex. Double mutants did not show grossly dysmorphic stereocilia by fluorescence microscopy at P28, and MYO15A appeared to be normally enriched at stereocilia tips in both *Cetn2* and *Cetn2; Cetn3* mutant hair cells (Fig. 5B). We conclude that CETN2 and CETN3 are both present in hair cells but that CETN3 plays a marginal role in hearing function compared to CETN2.

### Disruption of centrin-2 binding affects hearing and destabilizes myosin 15 at stereocilia tips

Recognizing that other calmodulin-like proteins outside the centrin family may act as light chains and bind in place of CETN2, we took a complementary approach and disrupted the CETN2 binding site in MYO15A. We generated a mouse model harboring R1940W in the endogenous *Myo15a* locus, the ortholog of the R1956W allele identified in a DFNB3 proband (*66*). Because the human variant was originally identified in compound heterozygosity with a motor domain mutation (A1548V), we modeled this genetic context by crossing *Myo15a^R1940W^* with the recessive null *Myo15a^sh2^ (shaker 2)* allele to generate *Myo15a^R1940W/sh2^* compound heterozygotes. Consistent with R1940W altering trafficking of CETN2 in HEK293 cell filopodia and stereocilia of electroporated cochlear hair cells (Figs. 3G, 4H), we observed that EGFP-CETN2 enrichment at stereocilia tips was reduced in *Myo15a^R1940W/sh2^* compared to control *Myo15a^+/sh2^* littermates at P32, more prominently so in IHCs than in OHCs (Fig. 5C). A similar outcome was observed in P4 hair cells from *Myo15a^R1940W^* homozygotes compared to heterozygotes (Fig. S5A).

ABR recordings revealed profound hearing loss at high frequencies (32 and 40 kHz) in *Myo15a^R1940W/sh2^* mice compared to *Myo15a^+/sh2^* littermates at one month of age (Fig. 6A). Hearing loss progressed to include frequencies within the optimal hearing range (16 and 24 kHz) by 2 months of age (Fig. 6B). We also tested *Myo15a^R1940W/R1940W^* homozygotes at 1 month of age, where ABR thresholds shifts were moderate but similarly limited to 32 and 40 kHz compared to wild-type and heterozygote littermates (Fig. S5B). Together, these results establish R1940W as a hypomorphic allele whose pathogenic effects are amplified in a sensitized null background (*shaker 2*) and exacerbated with age.

**Figure 6:**
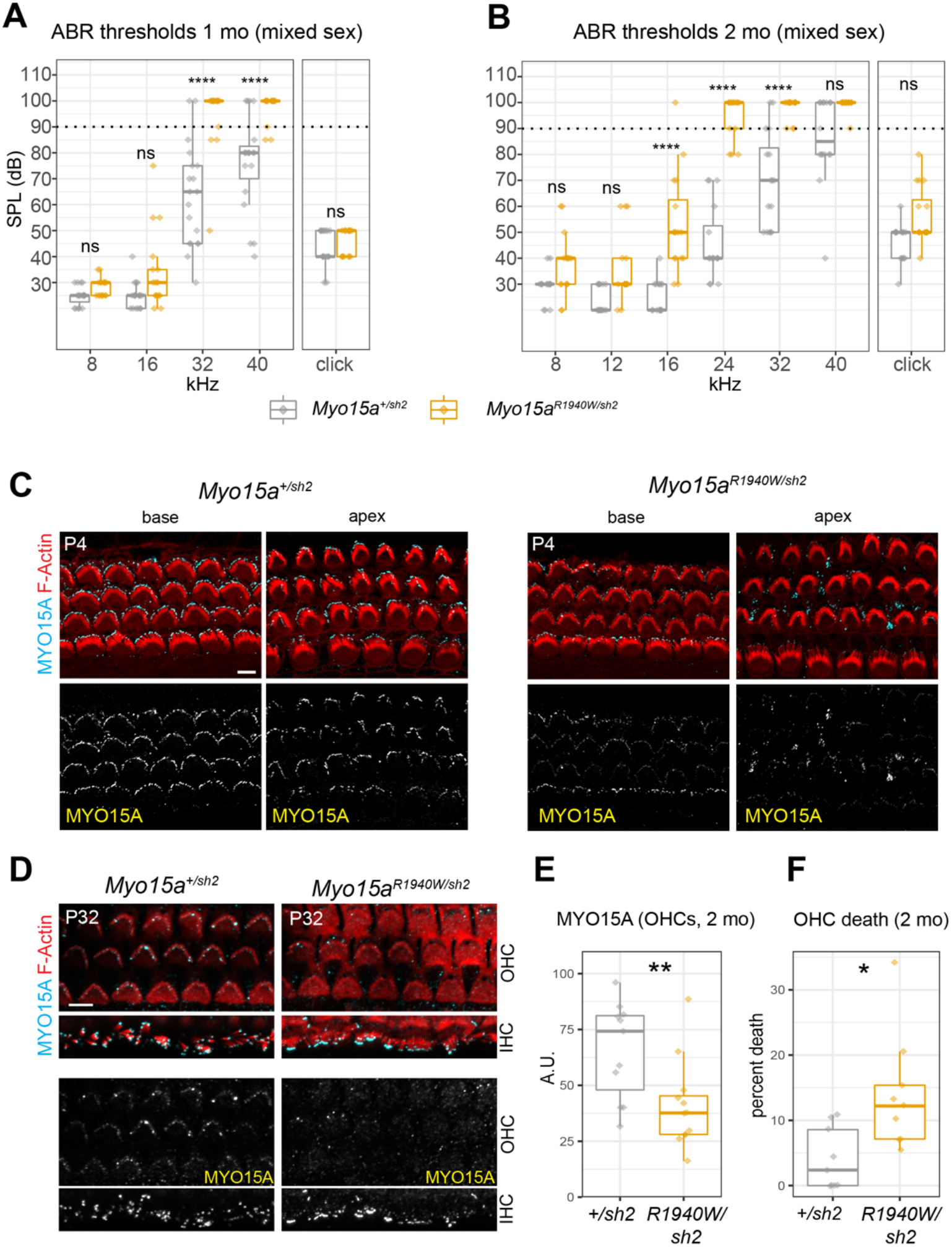
A patient-based variant in the IQ3 motif of MYO15A leads to progressive hearing loss and impaired MYO15A enrichment at stereocilia tips in mouse. (A-B) ABR thresholds from 1 month old (A) and 2 months old (B) mice measured from 8 to 40 kHz pure tones and broadband “click” stimuli for compound *R1940W* /*sh2* mutants compared to *+/sh2* controls. Males and females were pooled as three-way ANOVA did not reveal sex as a source of variance. Hearing loss progresses from high frequencies at 1 month to include > 16 kHz frequencies at 2 months. 1 month, N = 8 - 11 animals per condition for each sex. 2 months, N = 8 animals per condition for each sex. Points represent individual animals and boxplots indicate median, first and third quartiles, minimum and maximum. p-values were calculated by Tukey’s HSD test following significant two-way ANOVA. **(C-D)** MYO15A immunolabeling of P4 (C) and P32 (D) *R1940W* /*sh2* and *+/sh2* control cochleae at the cochlear base and apex (C) and mid (D). Tip signal is reduced in compound mutant OHCs at all ages and positions, whereas IHCs are affected only at the P4 apex and show normal enrichment by P32. **(E)** Quantification of OHC MYO15A tip signal in the cochlear mid-region at 2 months. N = 11 - 12 animals per condition. Points represent animals (17 - 60 individual OHCs averaged per animal for a total of n = 336 control and 405 *R1940W* /*sh2* OHCs). **(F)** Proportion of missing OHCs in 2 - month-old animals at the cochlear mid-region. N = 9 (101.4 x 101.4 µm) fields from N = 3 animals per condition. Points represent individual fields and boxplots indicate median, first and third quartiles, minimum and maximum. For (E) and (F), p-values were calculated using a Welch’s t-test. For all, **** p< 0.0001, *** p< 0.001, ** p< 0.01, * p < 0.05, ^ns^ p > 0.05. A.U., arbitrary unit. Scale bars, 5 µm.

We next hypothesized that a deficit in CETN2 enrichment would in turn interfere with phase separation and disrupt the normal accumulation of MYO15A at stereocilia tips. To test this, we immunolabeled endogenous MYO15A in cochlear hair cells from *Myo15a^R1940W/sh2^* and *Myo15a^+/sh2^* littermate controls at neonatal and adult stages. At P4, MYO15A tip enrichment was reduced in *Myo15a^R1940W/sh2^* hair cells along an apex-to-base gradient, more severely in OHCs, with basal IHCs retaining near-normal levels (Fig. 6C). Because hair cells differentiate at the base of the cochlea first (*75*), this pattern could reflect progressive recovery of MYO15A in IHCs as they mature. To determine whether impairment at tips persisted, we examined MYO15A localization in mature P32 cochleae. Consistent with the basal turn in neonates, P32 *Myo15a^R1940W/sh2^* IHCs in the middle turn showed MYO15A enrichment at stereocilia tips comparable to control littermates (Fig. 6D). In contrast, MYO15A tip enrichment remained reduced in *Myo15a^R1940W/sh2^* OHCs compared with control *Myo15a^+/sh2^* littermates (Fig. 6D). Since OHCs were more affected at both stages and hearing loss progressed to the 16 kHz region by two months (Fig. 6B), we quantified MYO15A at OHC stereocilia tips at this later stage in the mid-cochlear region. MYO15A tip enrichment was significantly reduced in 2-month-old *Myo15a^R1940W/sh2^* OHCs (Fig. 6E). We also observed missing OHCs in the mid-cochlear region (Fig. 6F), suggesting that OHC death contributes to the hearing loss at this stage. In conclusion, disruption of the MYO15A IQ3 domain by the R1940W allele reduces enrichment of MYO15A and CETN2 at stereocilia tips and causes hearing loss. The reduced enrichment of MYO15A at stereocilia tips was evident in both IHCs and OHCs during development but was no longer detectable in mature IHCs while persisting in OHCs that ultimately degenerate.

### Centrin-2 is sufficient to condense myosin 15

To understand how CETN2 contributes to the stability of MYO15A assemblies in both filopodia and hair cell stereocilia, we hypothesized that CETN2 could directly catalyze phase separation. To test this, we used dynamic light scattering (DLS) and confocal microscopy to directly measure the propensity of the purified EGFP-tagged MYO15A motor domain (M15) to condense *in vitro*. The properties of M15-3IQ bound to RLC, ELC, and CETN2 light chains were compared with M15-2IQ bound to RLC and ELC. To partially mimic the crowded environment at the tip of filopodia and stereocilia, where MYO15A is actively concentrated, we assayed protein complexes at a higher concentration (1 µM) *in vitro*. At low ionic strength (25 mM KCl), the hydrodynamic radius of M15-2IQ (29 ± 7 nm) was not significantly different from M15-3IQ (43 ± 10 nm), indicating that CETN2 alone was not sufficient to induce phase separation (Fig. 7A). We next explored whether divalent cations were necessary for phase separation, as reported for other centrins (*60*). The addition of 5 mM MgCl_2_ to the reaction buffer increased the hydrodynamic radius of M15-3IQ to over 1000 nm, whereas the matched treatment had no effect on M15-2IQ (Fig. 7A). A similar increase in hydrodynamic radius was observed for M15-3IQ with 1 mM CaCl_2_, indicating a general sensitivity to divalent cations (Fig. S6A). Using confocal microscopy to image the EGFP moiety, we visualized M15-3IQ samples incubated with 5 mM MgCl_2_ and detected large, irregularly shaped structures that frequently exceeded 5 µm in length (Fig. 7B). Critically, we did not observe particle formation for M15-3IQ in the absence of MgCl_2_, nor with M15-2IQ samples irrespective of MgCl_2_ (Fig. 7B). Increasing ionic strength from 25 mM to 500 mM KCl progressively inhibited M15-3IQ particle formation (Fig. 7A,B). FRAP analysis of M15-3IQ condensates revealed a mobile fraction of 21.7 ± 0.2 % (Fig. 7C,D,E), suggesting that they were gel-like and similar to MYO15A-2 condensates probed in HEK293 cells. We conclude that CETN2 is sufficient to condense the motor domain of MYO15A, and that phase separation is specifically triggered by divalent cations.

**Figure 7.**
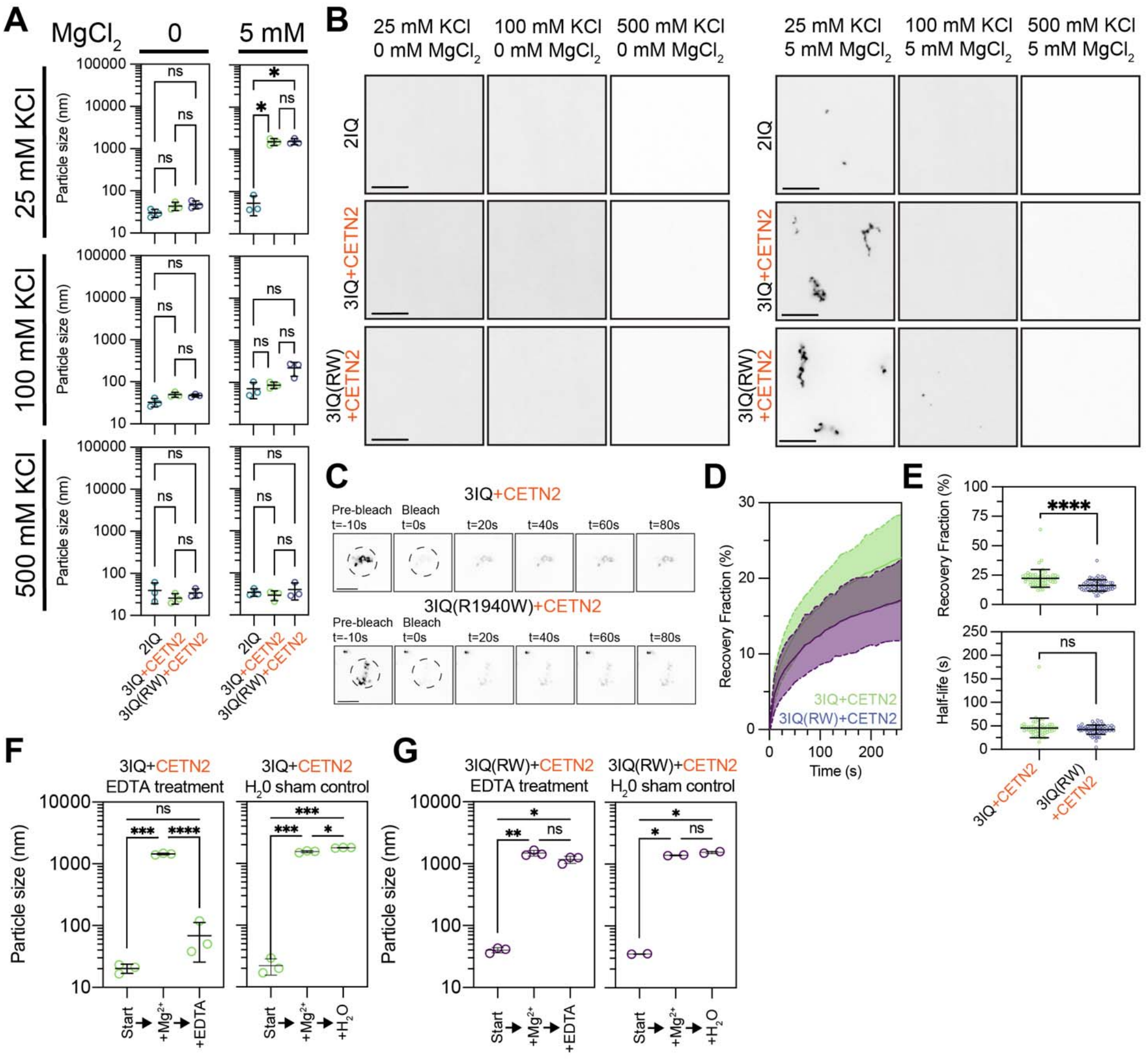
Centrin-2 acts as a cation sensor to phase-separate the MYO15A motor domain. **(A)** Dynamic light scattering (DLS) measurements of the purified EGFP-tagged MYO15A motor domain proteins (1 µM) measured at 25 °C. Tested constructs included M15-2IQ (with RLC, ELC), M15-3IQ and M15-3IQ^R1940W^ (with RLC, ELC, + CETN2). The addition of 5 mM MgCl_2_ induces formation of micron-sized particles, but this is inhibited by increasing the ionic strength of the assay buffer (N = 3 independent experiments, from 2 independent protein preparations; Brown-Forsythe and Welch ANOVA, with Dunnett’s T3 test). **(B)** Confocal images of EGFP fluorescence in a glass flow cell, using matched protein concentrations and buffer conditions in (A). Mg^2+^ induces phase separation only when MYO15A is bound to CETN2 (N = 3 independent experiments, 2 independent protein preparations). **(C)** Representative confocal time-lapse images of fluorescence recovery after photobleaching (FRAP) experiments used to probe condensate dynamics. **(D)** Averaged FRAP recovery curves for M15-3IQ and M15-3IQ^R1940W^ condensates. **(E)** Quantification of the condensate mobile fraction and recovery half-life (N = 55 condensates for M15-3IQ, N = 63 condensates for M15-3IQ^R1940W^, from 3 independent experiments and 2 independent protein preparations; Mann-Whitney U-test). **(F-G)** DLS measurements tracking the disassembly of 1 µM M15-3IQ (F) or M15-3IQ^R1940W^ (G) condensates following EDTA-mediated Mg^2+^ chelation in 25 mM KCl at 25 °C (N = 3 independent determinations from 2 protein preparations, except for M15-3IQ^R1940W^ + water N = 2 determinations, from 2 protein preparations, Brown-Forsythe and Welch ANOVA, with Dunnett’s T3 test). Water was added as a sham control. Scale bars are 5 µm in (B) and (C). Data are represented as mean ± SD. * p < 0.05, **p <0.01, ***p < 0.001, ****p < 0.0001, ns = not significant (p ≥ 0.05).

Divalent cations can induce dissociation of light chains as a general mechanism for regulating motor output (*76*, *77*). We next tested if Mg^2+^ ions were dissociating CETN2 and driving non-specific aggregation of MYO15A via exposed hydrophobic residues in the IQ3 region. M15-3IQ complexes were condensed using MgCl_2_, cross-linked with glutaraldehyde, and analyzed using denaturing SDS-PAGE. In the absence of crosslinker, M15-3IQ resolved into a high-molecular-weight heavy chain and three distinct light chains: ELC, RLC, and CETN2 (Fig. S6B). With the crosslinker added, the heavy chain shifted to a higher molecular weight, and the light chains were no longer resolved. These data are consistent with all light chains remaining associated with M15-3IQ in the condensed phase and argue that phase separation is not caused by light-chain dissociation.

The R1940W allele disrupted MYO15A retention at the tips of hair cell stereocilia *in vivo*, and we next hypothesized that this missense variant in the CETN2 binding site would disrupt condensate formation *in vitro*. The M15-3IQ(R1940W) variant still co-purified with CETN2 (Fig. 3C) and retained ATPase activity with a small, but statistically significant reduction in *k*_cat_ compared to wild-type M15-3IQ (Fig. 3D-F). Using DLS, the addition of 5 mM MgCl_2_ condensed M15-3IQ(R1940W) into micron-sized particles that were statistically indistinguishable from wild-type measured at low ionic strength (25 mM KCl) (Fig. 7A). Confocal microscopy revealed that condensed M15-3IQ(R1940W) formed irregularly shaped particles, qualitatively similar to M15-3IQ (Fig. 7B), that were inhibited by increasing buffer ionic strength (Fig. 7A,B). FRAP revealed a statistically significant change in the mobile fraction of M15-3IQ(R1940W) condensates, reduced to 16.3 ± 0.2% from 21.7 ± 0.2% measured for M15-3IQ, consistent with a change in material state (Fig, 7C,D,E).

To further explore changes in condensate structure induced by the R1940W deafness allele, we used DLS to characterize whether phase separation was reversible by chelating divalent ions with EDTA. For wild-type M15-3IQ proteins condensed with 5 mM MgCl_2_, subsequent addition of EDTA reduced particle sizes from 1442 ± 79 nm to 68 ± 37 nm (EDTA), demonstrating they were reversible (Fig. 7F). In stark contrast, EDTA elicited only a modest reduction for mutant M15-3IQ(R1940W), from 1430 ± 160 nm to 1170 ± 140 nm (Fig. 7G). Crosslinking analysis confirmed that the irreversibility of M15-3IQ(R1940W) condensates was not due to dissociation of the CETN2 light chain (Fig. S6B). In conclusion, CETN2 is sufficient to phase-separate the MYO15A motor domain and acts as a sensor that connects condensate assembly to divalent cation concentration. We further show that a deafness-causing mutation at the CETN2 binding site alters condensate stability, implicating the material state of MYO15A in the pathology of hearing loss.

## DISCUSSION

Our study reveals that the molecular motor myosin 15 (MYO15A) is an active condensate generator that operates in highly polarized cochlear hair cell stereocilia. By continually trafficking to the barbed ends of actin filaments oriented at the tips of filopodia and stereocilia, MYO15A actively concentrates itself above a phase-transition threshold, engineering the conditions necessary to support condensation. This active mode of condensate formation requires centrin-2 (CETN2), a light chain that binds the third IQ-like motif (IQ3) of MYO15A and is both necessary and sufficient to drive MYO15A phase separation *in vitro*. In hair cells, we show that CETN2 accumulates with the elongation complex (EC) at the tips of row 1 stereocilia, where an intact IQ3 motif stabilizes MYO15A. Our findings establish MYO15A phase separation as a fundamental organizing principle of the stereocilia tip density.

Phase separation allows MYO15A to diversify beyond its well-studied function as a motor that traffics along actin filaments. After MYO15A accumulates at the distal tip of an actin protrusion, we propose that it transitions into a condensed state that allows for its stable retention, and that of EC proteins in stereocilia. Although condensates were retrogradely returned to the cytosol via actin filament treadmilling in filopodia, condensates are likely retained at the tip in stereocilia because the central stereocilia actin core is stable (*78–80*). It follows that the flux of MYO15A proteins entering at the base of a stereocilium can remotely influence the concentration, and thus phase separation, at its distal tip, a distance of up to 50 microns in vestibular hair cells. An active concentration system has previously been described for kinesin-3 (KIF1C), where individual motors deliver mRNA cargoes along microtubules and use LLPS to concentrate and retain select mRNAs at the microtubule plus end (*10*). Our results indicate that myosin motors can utilize a similar strategy with actin filaments. The MyTH4-FERM family of MYO7A, MYO10, and MYO15A all traffic to the distal tips of bundled actin substrates (*81*), and MYO10 can self-concentrate to at least 100 µM at filopodia tips (*82*). Since MYO7A and MYO3A are additionally localized to stereocilia tips (*83–87*), we speculate that ATPase-dependent concentration might also create conditions supporting phase separation of these motors.

The formation of MYO15A condensates depends on CETN2, which we show is an endogenous light chain engaged in hair cell stereocilia. Light chains bind and stiffen the myosin neck domain to amplify motion generated within the ATPase, and light chain regulation of motor output is a central theme in the myosin superfamily (*58*). CETN2 did not alter the ATPase activity of truncated MYO15A, and both filopodia and stereocilia trafficking were functional in CETN2-binding mutants. CETN2 was instead required to trigger phase separation of the MYO15A motor domain in response to divalent cations *in vitro*. The MYO15A-2 developmental isoform, which includes the ATPase, CETN2 binding, and tail domains, produced a gel-like condensate with a markedly reduced mobile fraction compared to liquid-like condensates of MYO15A-headless, consisting of the tail MyTH4-FERM domains only. Mutation of the CETN2 binding interface did not revert MYO15A-2 condensates to a liquid-like state but instead resulted in their dissolution. CETN2 binding thus not only promotes MYO15A phase separation but also changes the condensate physical state from liquid-like to gel-like. Our study indicates that in addition to regulating mechanochemistry, light chains can also control the material properties and mesoscale organization of myosin motors.

CETN2 did not associate with MYO10 in our experiments; however, there is good evidence that centrin orthologs can bind to IQ-like sequences more generally. In yeast, centrin (Cdc31p) is recruited to the spindle pole body where it binds Sfi1 repeats that form an alpha-helix analogous to IQ domains (*88*), and centrin forms contractile filaments with myosin in the single-celled predatory ciliate *Lacrymaria* (*89*) and with Sfi1 in the myonemes of the giant ciliate *Spirostomum* (*90*); ultrafast systems that generate force in response to Ca^2+^ without utilizing ATP. These observations raise the exciting possibility that MYO15A and CETN2 may form a Ca^2+^-sensing force generation system within a condensed phase at the stereocilia tip compartment. Whilst the influx of Ca^2+^ through MET channels is mainly targeted at the shorter transducing stereocilia in rows 2 + 3 (*91*), recent data reveal MET channel-dependent spontaneous Ca^2+^ transients in row 1 stereocilia where MYO15A-2, CETN2 and EC proteins are located (*92*). Intriguingly, CETN2 did not strongly accumulate on the shorter transducing stereocilia rows, despite the long MYO15A-1 isoform being concentrated there and likely carrying the same IQ3 binding site (*49*). Other light chains may therefore occupy IQ3 on MYO15A-1 in transducing stereocilia, potentially tuning condensate properties row by row.

Reconstitution experiments *in vitro* have so far provided the most compelling model for how protein-dense regions form at the tips of stereocilia, where liquid-liquid phase separation of WHRN recruits MYO15A and other EC proteins via multivalent scaffolding interactions (*21*, *22*). Our study provides further evidence that the EC assembles not only through scaffold-driven interactions, but also through active concentration of its molecular components by MYO15A. Consistent with this, the electron-dense tip density is disrupted in *Myo15a* mutants (*25*, *51*), in which EC proteins and CETN2 (this study) are not detected at stereocilia tips. The stereocilia tip density is also disrupted in *Whrn* mutants, where MYO15A, EC proteins (*16*, *24*), and CETN2 (this study) are reduced at tips. It remains unclear whether the tip association of MYO15A and CETN2 is reduced in *Whrn* mutant hair cells because WHRN promotes phase separation and helps retain MYO15A, or because WHRN scaffolds the GPSM2-GNAI module, which is itself required for normal MYO15A levels at row 1 (*19*).

The biochemical and material properties of tip density condensates likely have important consequences for their function in hair cells. The actin cytoskeleton continually remodels at stereocilia tips (*25*, *41*, *78*, *80*), and tip densities in stereocilia, filopodia, and microvilli are proposed to be microenvironments that regulate actin polymerization (*93*). We hypothesize that phase separation builds this compartment, selectively and spatially concentrating MYO15A, CETN2, and EC proteins at the site of actin remodeling. What is known about these proteins in a condensed phase is limited, but consistent with this possibility. A population of short actin filaments is detected at hair cell stereocilia tips that are partially dependent upon MYO15A activity (*46*). The MYO15A motor domain can nucleate actin monomers *in vitro*, but only at higher micromolar concentrations, and not at 100 nM or below (*44*, *45*). Concentration of MYO15A within a condensed form may therefore be a mechanism to promote its nucleation activity. Whether other members of the EC have emergent properties as they transition from a dilute to condensed phase is an important area for future study.

The R1940W mutation disrupted the MYO15A-CETN2 interaction and caused hearing loss, confirming the physiological importance of the IQ3 binding interface towards hair cell function. Unlike the *shaker 2* mouse model, where a mutation inactivates the ATPase domain (*31*, *45*), the R1940W mutation permits MYO15A trafficking but alters the recruitment of CETN2 and possibly other light chain proteins, thereby modifying condensate properties. In *Myo15a^R1940W/sh2^* hair cells that model a clinically reported patient genotype (*66*), there was a transient reduction of MYO15A at row 1 stereocilia tips in IHCs and a sustained reduction in OHCs. Strikingly, this caused a progressive hearing loss without gross disruption of stereocilia morphology, in contrast with genetic inactivation of *Myo15a*, *Whrn*, *Eps8*, *Gpsm2*, or *Gnai3*, which results in stunted stereocilia alongside severe deafness (*15–18*, *31*). Our data suggest that MYO15A^R1940W^ remains motile and presumably delivers the EC, but is incompletely incorporated into the tip density, thus not accumulating to its normal level. An intact IQ3 motif is therefore not a core component of the stereocilia elongation machinery but instead retains MYO15A and fine-tunes properties of the tip compartment.

In mice, a deletion of *Cetn2*, or a double *Cetn2; Cetn3* knockout (i.e. *centrin* mutants) did not precisely mirror the phenotype of the *Myo15a^R1940W^* allele. MYO15A was normally enriched at stereocilia tips in *centrin* mutants, while depleted in *Myo15a^R1940W/sh2^* compound heterozygotes, and the hearing phenotypes also differed: *centrin* mutants had moderate ABR threshold elevations across all tested frequencies in females, whereas *Myo15a^R1940W^*^/sh2^ mutants showed profound high-frequency loss that progressed with age in both sexes. Several non-exclusive factors may explain these divergences. The R1940W substitution does not abolish the IQ-like interface as this variant still bound CETN2 and condensed with divalent cations *in vitro*. However, R1940W condensates *in vitro* showed a reduced mobile fraction and could not be dissolved by chelation; in stereocilia, such defective condensates may be more deleterious than ones lacking CETN2. We note that the R1940W mutation reduced CETN2 binding and MYO15A-2 condensate stability in cells, whereas the same variant increased condensate stability *in vitro*, potentially as a byproduct of truncating the tail domain. The genetic context also matters, as profound deafness was observed only when R1940W was characterized *in trans* to the *shaker 2* null, whereas *Myo15a^R1940W^* homozygotes had a mild, high-frequency deficit closer in magnitude to *centrin* mutants. Another calmodulin-family protein may occupy IQ3 when CETN2 is absent and be excluded by R1940W, but not by deletion of *Cetn2*. Finally, CETN2 is broadly expressed and localizes at centrioles in hair cells, so hearing loss in *Cetn2^del^* mice may also reflect a role outside the hair bundle. In stereocilia, we therefore consider that CETN2 is one determinant of MYO15A condensate stability rather than the sole IQ3 light chain, and that the R1940W allele impacts the integrity of the interface rather than CETN2 occupancy alone.

In summary, our study establishes how light chains coordinate with myosin-driven concentration to engineer the conditions necessary for phase separation and reveal how disruption to this condensation mechanism contributes to hearing loss. Whilst the functions of MYO15A and EC proteins have been studied at some length in a dilute phase, uncovering their emergent activities in a condensed phase will be key to understanding how the row 1 tip density functions, and how stereocilia continue to operate and adapt over many decades of life.

## MATERIALS AND METHODS

### Mammalian expression plasmids

Expression studies in HEK293 cells used the following plasmid expression constructs. pEGFP-C empty vector (Clontech), mouse pEGFP-C-MYO15A-2 (*27*), mouse pEGFP-C-MYO15A-2 (sh2) (*27*), pCAG mEmerald-LAMP1 (*94*), and bovine pEGFP-C-MYO10-HMM (*54*) are all previously reported. pEGFP-C-MYO15A-2(ΔIQ3) was generated by mutagenizing pEGFP-C-MYO15A-2 (encoding NP_874357.2) using inverse PCR (PrimeSTAR MAX, Takara Bio) to introduce an in-frame deletion of IQ3, removing the peptide SLLKFRSLVHTYVNRRRYLK (NP_874357.2, a.a. 748 – 767) and recombined using InFusion HD (Takara Bio); the resulting peptide breakpoint in the mutated expressed protein was QMRQ|EELS. To generate pEGFP-C-MYO15A-2(R1940W), inverse PCR was used to mutagenize pEGFP-C-MYO15A-2 and introduce the codon-optimized change CTGAAGTTC (CGT>TGG) TCCCTGGTG into the IQ3 domain. To maintain consistent nomenclature with the mouse model, the R1940W substitution is referenced relative to the long isoform MYO15A-1 (NP_034992.2), but the equivalent substitution in MYO15A-2 (NP_874357.2) is R753W. To generate pmCherry-C-CETN2, the coding sequence for mouse CETN2 (NP_062278.2) was synthesized (IDTDNA) and recombined into pmCherry-C (Clontech) using Infusion HD. Plasmids were verified by Sanger (EuroFins Genomics) or MinION nanopore (Plasmidsaurus) sequencing. Transfection grade plasmid DNA was prepared using endotoxin free purification kits (Enzo Life Sciences).

### Cell culture and spinning disk confocal microscopy

HEK293 cells were cultured in DMEM (#11995065, Thermo Fisher) supplemented with 10% heat-inactivtated fetal bovine serum (GeneSee Scientific) and maintained at 37°C with 5% CO_₂_. For all imaging experiments, 250,000 cells were plated onto a 35-mm glass-bottom imaging dish (CellVis, D35-20-1.5-N) pre-coated with 10 µg / mL fibronectin (FC010, Millipore Sigma) in PBS for 1 hour at 4°C. Cells were transfected using polyethyleneimine (#24765 PEIMax 40,000 MW; Polysciences) at a 4:1 PEI:DNA ratio. For MYO15A-2 transfections, 1.5 µg of plasmid DNA was used per imaging dish. For LAMP1-mEmerald and pEGFP-C empty vector (Clontech), 0.75 µg and 0.5 µg of plasmid DNA were used, respectively. PEI and DNA were diluted in PBS prior to mixing and added directly to cells in complete DMEM. Two workflows were used. For FRAP and membrane dye imaging, cells were plated directly onto the fibronectin-coated imaging dishes, transfected, and imaged the following day. For condensate quantification experiments and time-lapse imaging of MYO15A-2 and variants, cells were seeded into 6-well tissue culture plates, transfected, and following 24 hours, were replated onto fibronectin-coated imaging dishes, 3 hours prior to imaging.

HEK293 cells were imaged using an inverted microscope (Nikon Ti2-E) equipped with oil immersion objectives (CFI Plan Apochromat 60× 1.4 N.A., or CFI Apochromat TIRF 100× 1.49 N.A., Nikon), and a spinning disk confocal unit (CSU-X1, Yokogawa). Images were captured using a sCMOS (Prime 95B, Teledyne Photometrics) or qCMOS (ORCA Quest 2, Hamamatsu Photonics) camera controlled using NIS-Elements AR software (version 5.2, Nikon). Live-cell imaging was performed at 37 °C with 5% CO_2_ using a stage-top incubation system (Tokai HIT). Imaging conditions (laser power, exposure, and gain) were matched across samples for all fixed-cell experiments to enable direct intensity comparisons. For live-cell experiments parameters were optimized per condition, as only relative dynamics or puncta presence were compared.

### Filopodia condensate tracking

Cells expressing EGFP-MYO15A (wild-type, ΔIQ3, R1940W) were replated 24 hours after transfection onto fibronectin coated dishes (CellVis, D35-20-1.5-N) and allowed to adhere for 3-5 hours before imaging using a spinning disk confocal microscope (see above). Following subtraction of extracellular background fluorescence, puncta were detected and tracked using TrackMate (*67*) in FIJI (estimated blob diameter, 0.5 µm; automatic detection threshold; Simple LAP tracker; maximum linking and gap-closing distances, 1 µm; maximum frame gap, two frames). Puncta coordinates and fluorescence intensities were exported to MATLAB, where fluorescence intensities were linearly interpolated at 0.1 µm intervals of retrograde displacement. Fluorescence intensities were normalized to the first measurement of each punctum following its displacement from the filopodial tip and plotted as a function of retrograde displacement.

### Fluorescence recovery after photobleaching (FRAP)

FRAP experiments were performed in HEK293 cells 24 hours post-transfection. Images were captured using confocal spinning disk microscopy on an incubated stage (see above) whilst photobleaching using a miniscanner (Bruker) fed by a 405 nm laser (100 mW CW, 50% power, 1000 µs pixel dwell time) with a neutral density filter in the excitation light path (OD 1, ThorLabs). Circular ROIs encompassing individual condensates were bleached and their recovery kinetics monitored using timelapse microscopy. Images were background subtracted using an ROI outside the cell, and intensity values were normalized to the pre-bleach baseline. Fluorescence recovery curves were fitted with a single exponential function using nonlinear regression in GraphPad Prism.

### Membrane colocalization

HEK293 cells were transfected on fibronectin-coated dishes (CellVis, D35-20-1.5-N) with EGFP-MYO15A-2, EGFP-MYO15A-headless, or LAMP1-mEmerald. After 24 hours, CellBrite Red Cytoplasmic Membrane Dye (Biotium) was diluted 1:200 in pre-warmed complete DMEM and incubated for 20 minutes at 37°C, followed by two media washes. Spinning disk confocal images were acquired from live cells using 488 nm (EGFP) and 647 nm (CellBrite Red) laser lines. Line scans (3-pixel width) were drawn through condensates or LAMP1-positive vesicles using FIJI, and Pearson’s correlation coefficients (r) were calculated in Excel to measure colocalization between EGFP and membrane dye signal.

### Quantification of MYO15A localization in filopodia and cytoplasmic condensates

To quantify MYO15A accumulation at filopodia tips, HEK293 cells were transfected directly on fibronectin-coated dishes and fixed 24 hours later with 4% paraformaldehyde (EMS Diasum) in PBS for 10 min and then washed with PBS. Cells were permeabilized using 0.1% Triton X-100 in PBS for 15 minutes, and stained with DAPI (1.5 µg/mL, 15 minutes) and CF647-phalloidin (1:200 dilution, 20 minutes, Biotium). Images were captured using a confocal spinning disk system (see above). The average EGFP fluorescence intensity was measured within a circular ROI (1 µm diameter) positioned at the distal tip of phalloidin-labeled filopodia and corrected for extracellular background fluorescence.

Quantification of cytoplasmic condensates was performed in live cells to avoid fixation artifacts. HEK293 cells were transfected overnight and replated approximately 3 hours before imaging. Z-stacks of live cells were acquired using a spinning disk confocal microscope (see above) and a 0.2 µm axial step size. Images were corrected for extracellular background fluorescence. Using NIS-Elements AR software, condensates were segmented and counted in 3D using an intensity threshold set at 7 standard deviations above the mean fluorescence of a region within the cell body. Objects smaller than 0.3 µm³ were excluded. MYO15A expression in each cell was estimated by dividing the integrated EGFP fluorescence by the cell volume and normalizing to the mean WT MYO15A expression within each imaging session.

### Quantification of CETN2 localization at filopodia tips

Cells were seeded into 6-well plates (250,000 cells / well) and transfected with EGFP-MYO15A-2, EGFP-MYO10, EGFP-MYO15A-2 (ΔIQ3), or EGFP-MYO15A-2(R1940W). The following day, cells were replated onto fibronectin-coated dishes (CellVis, D35-20-1.5-N) and incubated overnight. Cells were fixed with 4% PFA, permeabilized with 0.1% Triton X-100 and blocked with 2% (w/v) bovine serum albumin (BSA) in PBS. Cells were immunostained with rabbit IgG anti-CETN2 (ProteinTech, 1:500) followed by a secondary Alexa Fluor 568 goat anti-rabbit IgG (1:1000). Labeled cells were imaged using a confocal spinning disk microscope (see above). Excitation laser power and camera exposures were held constant across experimental conditions to allow for fluorescence intensity comparisons. Line scans were drawn along individual filopodia using the EGFP-tagged myosin signal as a guide and analyzed using the previously described NanoSPD software in MATLAB (*95*). The position of maximal EGFP fluorescence was used to define the filopodial tip, and the corresponding CETN2 immunofluorescence intensity was measured at the same position.

### Expression of MYO15A in Sf9 insect cells

Recombinant baculovirus encoding truncated mouse MYO15A motor domain constructs were generated using the biGBac multigene expression system (*96*). BiGBac compatible pFastbac or pLIB entry vectors, each containing a gene expression cassette (GEC) coding for the gene of interest, were prepared using PCR (PrimeSTAR MAX) and InFusion HD (Takara Bio) cloning: 1) mouse MYO15A-3IQ (a.a. 1-767, NP_874357.2) with a C-terminal mEGFP (A207K) and FLAG tag, 2) mouse MYO15A-2IQ (a.a 1-743) with mEGFP and FLAG, 3) mouse UNC45A (AAH04717.1), 4) mouse essential light chain, MYL6 (NP_034990.1), 5) mouse regulatory light chain, MYL12B (NP_075891.1), 6) mouse centrin-2, CETN2 (NP_062278.2). UNC45A was included to increase the quality and yield of functional MYO15A, as previously described (*29*, *52*). pLIB vectors were PCR amplified using specific biGBac primers to ligate GECs into the final pBIG1a vector using Gibson assembly (NEB). Using this approach, we generated the following baculoviral transfer vectors, pBIG1a MYO15A-3IQ, UNC45A, MYL6, MYL12B, CETN2, and pBIG1a MYO15A-2IQ, UNC45A, MYL6, MYL12B. The pathogenic variant MYO15A-3IQ(R1940W) was generated by PCR-directed mutagenesis of the pBIG1a vector expressing MYO15A-3IQ, using the approach described above. All plasmids were sequence verified using Sanger (EuroFins Genomics) or MinION nanopore sequencing (PlasmidSaurus). Recombinant bacmid DNA was prepared using DH10 Bac2Bac cells using the manufacturer’s protocol (Life Technologies) and transfected into Sf9 cells using PEI to generate P1 baculovirus. Sf9 cells (Expression Systems) were grown in serum-free ESF-921 media at 27 °C in suspension culture. For protein expression, Sf9 cells were infected at a density of 2 x 10^6^ cells·mL^-1^ using a multiplicity of infection (MOI = 1). Sf9 cells were infected with baculovirus expressing MYO15A-3IQ, MYO15A-3IQ(R1940W), or MYO15A-2IQ, and harvested by centrifugation (1,000 x *g*) after 72 hours. In a subset of experiments, cells were infected with baculovirus encoding MYO15A-2IQ (MOI = 5) and CETN2 (MOI = 5). Cell pellets were flash-frozen in liquid nitrogen and stored at −80 °C.

### Protein purification

Actin was extracted from rabbit skeletal muscle acetone powder (Pel-Freeze) as described (*97*), and purified by one round of polymerization and depolymerization. Actin was then dialyzed against 1 L polymerization buffer (mM) MOPS pH 7.0 (10), KCl (50), MgCl_2_ (2), EGTA (0.5), ATP (0.2), DTT (1), and NaN_3_ (1) for 3 hours at room temperature, followed by 3 hours at 4 °C. Samples were dialyzed overnight against (mM) MOPS pH 7.0 (4 mM), MgCl_2_ (2 mM), EGTA (0.1 mM), DTT (1), and NaN3 (3 mM) and stored on ice. Protein concentration was determined by UV absorbance at 290 nm (ε = 26,600 M^-1^·cm^-1^).

Recombinant MYO15A was purified as previously described (*29*). Frozen cell pellets were lysed in a Dounce homogenizer in extraction buffer (mM): MOPS pH 7.2 (10), NaCl (500), EGTA (1), MgCl_2_ (10), ATP (2), PMSF (0.2), DTT (0.1), NaN_3_ (1), leupeptin (2 μg·mL^-1^), protease inhibitor cocktail (Halt EDTA-free, Thermo Scientific). Lysates were clarified at 48,000 x *g* for 30 min and incubated with anti-FLAG M2 affinity resin (Millipore Sigma) for 3 hours at 4°C. Resin was washed with high salt buffer (concentrations in mM): MOPS (10), NaCl (500), EGTA (1), MgCl_2_ (5), ATP (1), PMSF (0.1), DTT (0.1), NaN_3_ (1), leupeptin (2 μg·mL^-1^), pH 7.2, followed by low-salt buffer (concentrations in mM): MOPS (10), NaCl (60), EGTA (1), PMSF (0.1), DTT (0.1), NaN_3_ (1), leupeptin (2 μg·mL^-1^), pH 7.0. Protein was eluted in low salt buffer supplemented with 0.2 mg·ml^-1^ 3xFLAG peptide (American Peptide). For preparative purifications, FLAG eluates were fractionated by anion exchange chromatography (MonoQ 5/50 GL; Cytiva) with a 160 CV linear gradient to 1M NaCl in (concentrations in mM): MOPS pH 7.0 (10), NaCl (0.1 - 1), EGTA (1), PMSF (0.1), DTT (1), and NaN_3_ (1). The major fraction eluting at ∼ 31 mS·cm was collected and concentrated (10,000 MWCO; Millipore Sigma). The sample was then resolved by size exclusion chromatography (Superdex 200; Cytiva) with isocratic elution in buffer (mM): MOPS pH 7.0 (10), KCl (100), EGTA (0.1), PMSF (0.1), DTT (1). M15-3IQ and M15-2IQ eluted as single peaks and were concentrated before storing on ice for experiments. Protein concentration was quantified by UV absorbance at 280 nm (assuming 1:1:1, M15-2IQ,RLC,ELC, ε = 88,020 M^-1^·cm^-1^; assuming 1:1:1:1, M15-3IQ,RLC,ELC,CETN2, ε = 92,490 M^-1^·cm^-1^).

### ATPase assays

Steady-state ATPase activity was measured using an NADH-coupled spectrophotometric assay at 20 ± 0.1 °C. Reactions contained 30 nM myosin in assay buffer (concentrations in mM): MOPS (10) pH 7.0, KCl (25), CaCl_2_ (0-1), MgCl_2_ (5), MgATP (2), DTT (1), lactic dehydrogenase (40 U·mL^-1^, Millipore-Sigma), pyruvate kinase (200 U·mL^-1^, Millipore-Sigma), NADH (0.2), and phosphoenolpyruvate (1). F-actin was titrated into the reaction as indicated. NADH absorbance (ε = 6,220 M^-1^·cm^-1^) was continuously monitored at 340 nm on a dual-beam spectrophotometer (UV-1800, Shimadzu) to measure ADP production resulting from ATP hydrolysis. Linear regression was used to extract the steady-state rate of ADP production (GraphPad Prism). These rates were corrected by subtracting the basal activity of myosin (without F-actin). Corrected steady-state rates were plotted against [F-actin] and fit to a rectangular hyperbola to determine *k*_cat_ and *K*_ATPase_ (GraphPad Prism).

### Dynamic light scattering

Hydrodynamic radius was measured at 25 °C using a Zetasizer Ultra (Malvern Panalytical). MYO15A-2IQ, MYO15A-3IQ, and MYO15A-3IQ(R1940W) (1 µM each) were prepared in (concentrations in mM): MOPS pH 7.0 (10), KCl (25 - 500), DTT (1), EGTA (0.1), and MgCl_2_ (0-5). Mg^2+^ free samples were equilibrated for 2 mins before initial measurement. MgCl_2_ was added (5 mM final) and samples remeasured after 5 mins. For reversibility experiments, EDTA (7.5 mM final) was added, and a third measurement was taken after a further 5 mins incubation. Volume matched additions of water served as a sham control.

### In vitro condensate imaging and FRAP

Coverslips (#1.5, ThorLabs) were cleaned by sequential sonication in 1-2% Hellmanex (Hellma), 100% ethanol, and MilliQ water (10 min each), dried under N_2_, and plasma cleaned in argon for 5 min (ZEPTO, Diener Electronic). Coverslips were functionalized with mPEG-silane (2 mg·mL^-1^) and biotin-PEG-silane (2 µg·mL^-1^; Laysan Bio) in 96% ethanol / 0.1% HCl (v/v) at 70 °C for 1 h, rinsed with 96% ethanol, followed by MilliQ water, and dried under N_2_. Flow chambers were built using double-sided tape to form a 2 mm channel between a functionalized coverslip and glass slide. MYO15A-3IQ and MYO15A-3IQ(R1940W) (1 µM) in assay buffer (concentrations in mM): MOPS pH 7.0 (10), KCl (25 – 500), DTT (1), EGTA (0.1), MgCl_2_ (0 - 5), were introduced into the flow chamber and imaged after a 5 mins incubation at room temperature. Samples were visualized on a confocal spinning disk microscope (Nikon, see above) using a 100x oil-immersion objective (CFI Apochromat TIRF, NA 1.49). For FRAP experiments, condensates were bleached with a 405 nm laser (20% power 100 mW C.W., 100 ms pixel dwell time, 1 ND optical density filter), and fluorescence recovery recorded for 5 mins using time-lapse microscopy. Fluorescence was measured within a circular ROI encompassing the condensate, and the recovery phase was fit to a single exponential function to extract the half-time and mobile fraction.

### SDS-PAGE analysis and chemical crosslinking

Purified proteins were analyzed using SDS-PAGE and resolved on a 4-12% Bis-Tris PAGE gel (Life Technologies) before staining with Coomassie G-250 and imaging (Odyssey XF, LICORbio). For chemical crosslinking, MYO15A-3IQ and MYO15A-3IQ(R1940W) (5 µM) were incubated in assay buffer (concentrations in mM): MOPS pH 7.0 (10), KCl (25), DTT (1), EGTA (0.1), MgCl_2_ (0 - 5) for 5 mins at 25 °C. Glutaraldehyde (EMS Diasum) was added to 1% (v/v) and reactions were incubated for 10 mins with gentle mixing, then quenched with 250 mM glycine pH 7.0 followed by addition of 10 mM DTT and SDS sample buffer. Samples were heated at 95 °C for 5 mins and resolved on a 4-12% Bis-Tris gel and stained with Coomassie G-250.

### AlphaFold3 structure prediction

The structure of MYO15A-3IQ complexed with RLC, ELC and CETN2 was predicted using the AlphaFold 3 web server. Inputs comprised *Mus musculus* MYO15A-3IQ (residues 1-767; NP_874357.2) with C-terminal mEGFP and FLAG moieties, ELC (MYL6; UniProt Q60605), RLC (MYL12B; NP_075891.1), and CETN2 (NP_062278.2) Model quality was assessed by predicted aligned error (PAE), pLDDT, pTM, and ipTM scores.

### Mouse strains and husbandry

*Egfp-Cetn2* mice were derived from STOCK *Tg(CAG-Arl13b/mCherry)1Kvand Tg(CAG-EGFP/CETN2)3-4Jgg/KvandJ* (MGI:5645697) (*98*), and the *Arl13b-mCherry* allele was selectively bred out. *Myo15a^shaker^ ^2^* (MGI:1857036) (*31*) and *Whrn^whirler^* mice (MGI:1857090) (*15*) were obtained from The Jackson Laboratory*. Cetn2^del^*, *Cetn3^del^,* and *Myo15a^R1940W^* mice were generated by electroporation of CRISPR/Cas9 reagents into mouse zygotes as described (*99*). Guide RNAs specified in Table 1 were used to delete exons 2-4 in *Cetn2* and exon 3 in *Cetn3.* For *Cetn2*, the resultant 2489 bp deletion encompassed TCAATTGTACATGTGTATTA …T CTAAATGACAAATAGCACA. For *Cetn3*, the 1155 bp deletion encompassed TCAGTCCCAGGTTTTGTCTC … GTTAGGCTCTGTACTCACTA. Guide RNAs and donor DNA sequence used to generate *Myo15a^R1940W^* are specified in Table 1. Two alterations were introduced: a codon-optimized switch to create the single amino acid change R>W at position 1940, and one G>A SNP to create a silent mutation that introduces the ApoI restriction site for genotyping purposes. Resultant changes were TGCTGAA(G>A)TTC(CGT>TGG)TCCCTGG. For each strain, founders were sequenced at the mutagenesis site and bred for at least 2 generations with wild-type C57BL6/J mice to segregate out potential non-specific mutations. *Egfp-Cetn2, Cetn3^del^*, and *Myo15a^R1940W^* strains were maintained in the C57BL6/J background. *Cetn2^del^* was maintained either in C57BL6/J or in a mixed C57BL6/J x BALBc/J background to reduce the penetrance of hydrocephalus. The *Cetn2^del^; Cetn3^del^* double mutant colony was also maintained on a mixed C57BL6/J x BALBc/J background. *Myo15a^sh2^* and *Whrn^wi^* were maintained in their respective mixed backgrounds. Genotyping strategies for all strains are provided in Table 2. Unless otherwise specified, animals of both sexes were used for experiments.

**Table 1.**
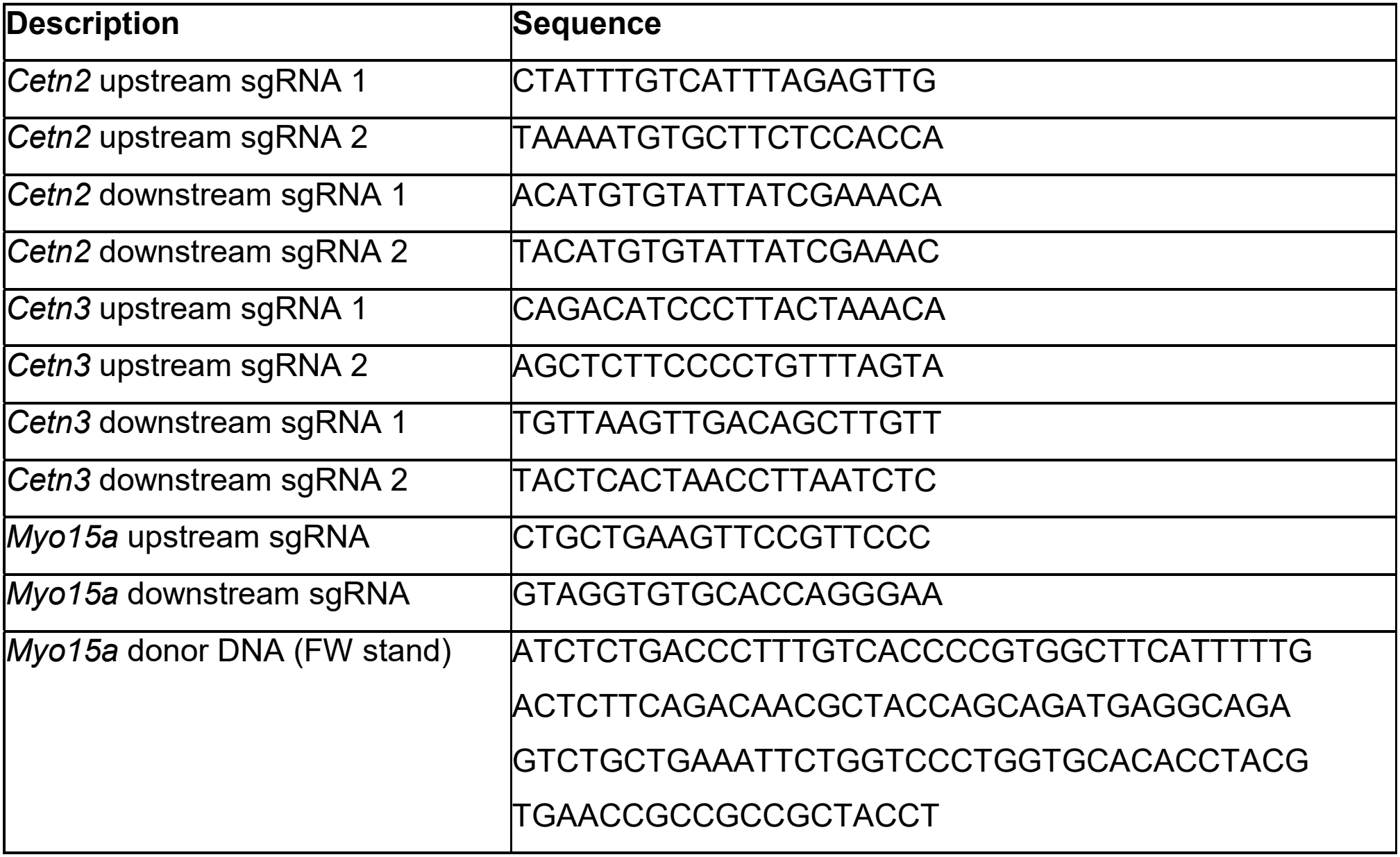
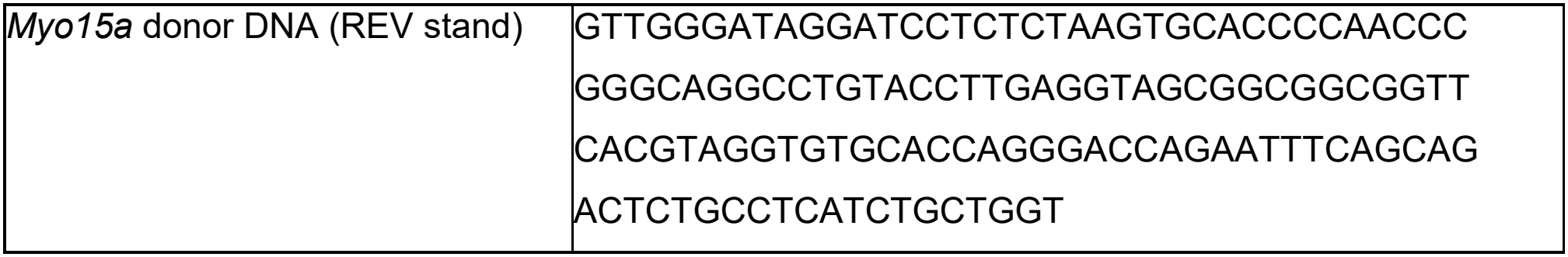
CRISPR guide RNAs and oligo donor.

**Table 2.**
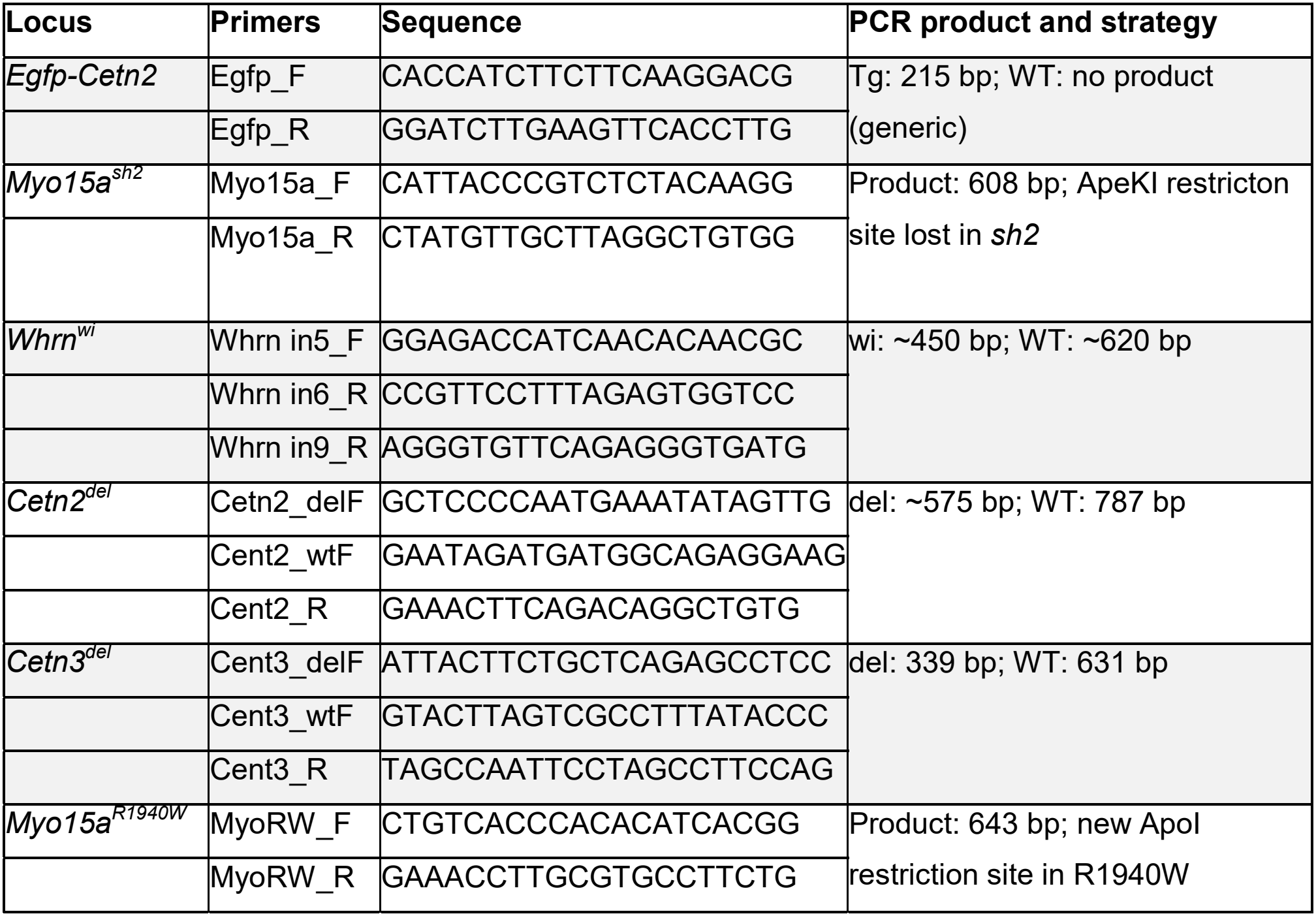
Genotyping strategies.

Animals were housed under standard housing conditions (14 hours light / 10 hours dark cycle, ambient temperature and normal humidity). All animal work was reviewed and approved by the Animal Care and Use Committee of the Jackson Laboratory.

### Tissue collection, immunolabeling and whole mount slide preparation

For embryonic and neonatal tissues, inner ears (IEs) were collected and quickly dissected to expose the cochlear sensory epithelium. Tissues were fixed in 4% paraformaldehyde (PFA; 15710, Electron Microscopy Sciences) in PBS for 15 minutes at room temperature under gentle agitation before removing the tectorial membrane. For adult tissues, whole IEs were extracted, round and oval windows were cleared, then a hole was poked in the bone at the cochlear apex to facilitate fixative entry. IEs were immersion-fixed in 4% PFA in PBS for 1 hour at 4°C, rinsed in PBS, and incubated in 0.11M EDTA at room temperature overnight to decalcify. IEs were then dissected further to divide the cochlea into 3 roughly equal segments, trim down bony tissue and lateral wall, and remove the tectorial membrane.

For immunolabeling, fixed and dissected tissues were permeabilized and blocked using 1% BSA in PBS with 0.5% Triton X-100 for 1 hour at room temperature. Tissues were incubated in primary antibodies (Table 3) in PBS and 0.025% sodium azide overnight at 4°C. Tissues were then washed 3 times in PBS with 0.05% Triton-X100 for 10 mins at room temperature under agitation, then incubated with fluorescent secondary antibodies and phalloidin (Table 3) in PBS overnight at 4°C. Tissues were washed 4 times in PBS with 0.05% Triton X-100 for 10 minute increments at room temperature under agitation. Prior to mounting, tissues were post-fixed with 4% PFA for 1 hour at room temperature under agitation and again rinsed in PBS. For adult cochlear tissues, additional dissection was performed to ensure that the sensory epithelium laid flat and free of bony tissue. Whole mounts were prepared on positively charged slides (M1021, Denville Scientific) with #1.5 18×18mm coverslips (48366, VWR) in 40 μL 10% Mowiol (475904, EMD/Millipore; in 0.1M Tris-Cl pH 8.5). For adult tissues, 2 layers of Scotch office tape were used as spacers between the slide and coverslip, and nail polish was used to seal the coverslip after drying.

**Table 3.**

| **Antibody/Dye** | **Source** | **Dilution** |
|---|---|---|
| CETN2 | Proteintech 15877-1-AP | 1:400 |
| CETN3 | Proteintech 15811-1-AP | 1:400 |
| EPS8 | BD Biosciences 610143 | 1:200 |
| GNAI3 | Santa Cruz Biotechnology sc-262 | 1:400 |
| GPSM2 | Sigma-Aldrich HPA007327 | 1:200 |
| MYO15A (pan isoform PB48) | Bird lab | 1:400 |
| WHRN HL5136 | Bird lab | 1:400 |
| Donkey anti-mouse AF647 | ThermoFisher A-31571 | 1:500 |
| Donkey anti-rabbit AF488 | ThermoFisher A-21206 | 1:1000 |
| Donkey anti-rabbit AF555 | ThermoFisher A-31572 | 1:100 |
| Donkey anti-rabbit AF647 | ThermoFIsher A-31573 | 1:500 |
| AF555-Phalloidin | ThermoFisher A34055 | 1:400 |
| AF647-Phalloidin | ThermoFisher A22287 | 1:500 |
| FITC-Phalloidin | Sigma-Aldrich P5282 | 1:400 |

### Hair cell confocal microscopy

Confocal images were captured using a Zeiss LSM 800 with a 63x NA1.4 oil immersion objective and ZEN 2.6 software (Carl Zeiss AG). Airyscan mode was used for representative images in Figure 4B-E, G-H; Figure 5; Supp. Figure S3A-C, E; and Supp. Figure S4 and confocal mode was used for representative images in Figure 4A, F; Figure 6; Supp. Figure S3D; Supp. Figure S5 and all quantifications. Raw Airyscan files were processed in ZEN 2.6 using automatic filtering. Representative images were processed in Photoshop CC 2025 (Adobe), using the Levels tool to adjust tonal range (black input, white input, gamma value) for each channel. Identical adjustments were made for control and mutant comparisons. For quantified images, uniform acquisition parameters (laser intensity, gain) were used within datasets.

### Hair cell image quantification

Manders’ correlation coefficients M1 and M2 in Figure 4D were calculated using the Coloc2 plugin in ImageJ. ImageJ was used to quantify signal intensity in immunostainings (Figure 6E) or EGFP-Cetn2 (Figures 4G-H, S3E) fluorescence by background-subtracted mean grey value of ROIs encapsulating the stereocilia tip region. In cases where Z-stack images were used, the slice with the brightest signal was used for each selection. For Figure 4G and Supp. Figure S3E, fluorescence intensity is calculated as percentage above cellular background signal by dividing average stereocilia tip signal by an equal area ROI on the cuticular plate region of the same hair cell. For explant quantifications in Figure 4H, an ROI encapsulating the entire tip region was measured as a ratio against an adjacent ROI encapsulating the bare zone region of the cuticular plate. OHC death was quantified using the Cell Counter plugin for ImageJ (Figure 6F). Dead OHCs were identified with phalloidin labelling by the F-actin “scars” left behind when the HC is extruded from the epithelium (*100*).

### Cochlear culture and hair cell electroporation

Inner ears from hemizygous transgenic *Egfp-Cetn2* embryos were harvested at E13.5 in HBSS with 5 mM HEPES. Plasmid vectors driving HaloTag-Myo15a-2 (wt, ΔIQ3, or IQ3 R1940W) cDNA expression were combined with Fast Green FCF (0.05%; F7252, Sigma) as a tracer. Plasmids were injected manually at a concentration of 2.5 μg/μl in the cochlear duct using a Wiretroll capillary and plunger (53507-426, Drummond). Injected inner ears were electroporated (BTX ECM830; 27 V, 27 ms, 6 square pulses at 950 ms intervals) and the condensed mesenchyme was removed to isolate the cochlear labyrinth. Cochleae were embedded in 50% Matrigel (CB40234, Corning) in DMEM. Cochlear explants were then cultured for 6 days in DMEM supplemented with 10% fetal bovine serum and 10 μg/ml ciprofloxacin (17850; Sigma). Explants were fixed for 15 minutes in 4% PFA at room temperature and permeabilized as detailed above. To label HaloTag-Myo15a, explants were then incubated with TMR-conjugated HaloTag ligand (0.5 µM; G8252, Promega) for 30 minutes at room temperature, before being incubated with fluorescent phalloidin and mounted on slides as detailed above.

### Auditory brainstem response measurements (ABR)

During auditory measurements, mice were anesthetized using a ketamine (100mg / kg) / xylazine (10 mg / kg) mixture delivered via intraperitoneal injection and kept on a supplemental heating pad (FHC Inc.) in a sound-proof chamber. BioSig software (Tucker-Davis Technologies) and an RZ6 Multi-I/O Processor System (Tucker-Davis Technologies) were used with a Medusa4Z 4-channel amplifier (Tucker-Davis Technologies). Platinum needle electrodes (NS-S83018-R9-10, Rochester) were placed subdermally at the cranial vertex (active), under the left outer ear (reference), and in the right thigh (ground). ABRs were recorded in an open-field configuration. “Click” stimuli consisted of broadband noise (0.1 ms duration, single-channel, mono-phasic square wave; 21 stimuli/second, average waveforms from 512 stimuli) presented in a sound pressure level (SPL) series of 90 dB through 10 dB in decrements of 10 dB. Pure tone bursts ranged from 8-40 KHz (21 stimuli/second, average waveforms from 512 stimuli), presented in a SPL series of 90 dB through 20 dB in decrements of 5 dB. ABR thresholds were determined by visualizing evoked potential waveforms across reducing dB increments and identifying the lowest SPL in which wave I could be reliably identified.

### Data visualization and statistical analysis

Statistical analyses and graphical plots for data in Figures 1, 2, 3, 7, S1, S2, and S6 were performed using Microsoft Excel (v16.118) and GraphPad Prism (v9.0). Analyses for Figures 4, 5, 6, S3, and S5 were performed using R (v3.6.2) and RStudio (v1.3.1056) with the tidyverse package. Plots were generated with the ggplot2 package. Statistical tests were performed using base R and the rstatix package. Boxplots were generated where the center represents the median value, the lower and upper hinges represent the first and third quartiles, and the whiskers extend to the maximum value within 1.5 * inter-quartile range of the upper hinge, and the minimum value within 1.5 * inter-quartile range of the lower hinge. Samples sizes, statistical tests applied and p-values are detailed in the figure legend for each graphical representation.

## DATA AVAILABILITY

The raw data that support the findings of this study are available from the corresponding authors upon request.

## ACKNOWLEDGEMENTS

We are grateful to members of the Bird and Tarchini laboratories for critical reading of the manuscript and insightful discussions. pCAG mEmerald-LAMP1 was a gift from Franck Polleux (RRID: Addgene_168513), pLIB was a gift from Jan-Michael Peters (RRID: Addgene_80610). We thank the Genome Engineering Technology group at The Jackson Laboratory for their help generating the *Cetn2^del^, Cetn3^del^,* and *Myo15a^R1940W^* models, and staff at the UF Mass Spectrometry Research and Education Centre. This work was supported by grants from the National Institutes of Health, R01DC018827 (to JEB), R01DC015242 and R01DC018304 (to BT), R35GM146877 (to JG), F31DC020345 (to EH), F31DC021881 (to ZGM), S10OD021758-01A1, and S10OD030250-01A1 The content is solely the responsibility of the authors and does not necessarily represent the official views of the National Institutes of Health. The funding bodies had no role in study design, data collection or analysis, decision to publish, or preparation of the manuscript.

## ARTIFICIAL INTELLIGENCE USE DISCLOSURE

The original draft of this manuscript was prepared by the authors. The authors used Microsoft CoPilot (version 2.20261215.33.0), Claude (Sonnet 5) and Grammarly (version 1.128.0.0) to edit the text for clarity. The authors reviewed all edits and take full responsibility for the final content of the manuscript. No generative AI tools were used in data analysis or generation of figures.

## AUTHOR CONTRIBUTIONS

Conceptualization: EH, ZGM, JBH, JG, BT, JEB.

Investigation: EH, ZGM, JBH.

Formal analysis: EH, ZGM, JBH.

Writing: original draft: EH, ZGM, JBH, BT, JEB.

Writing: review and editing: All authors.

Project administration: BT, JEB.

Funding acquisition: EH, ZGM, BT, JEB.

## COMPETING INTERESTS

The authors declare no competing interests.

---

**Supplemental Figure S1.**
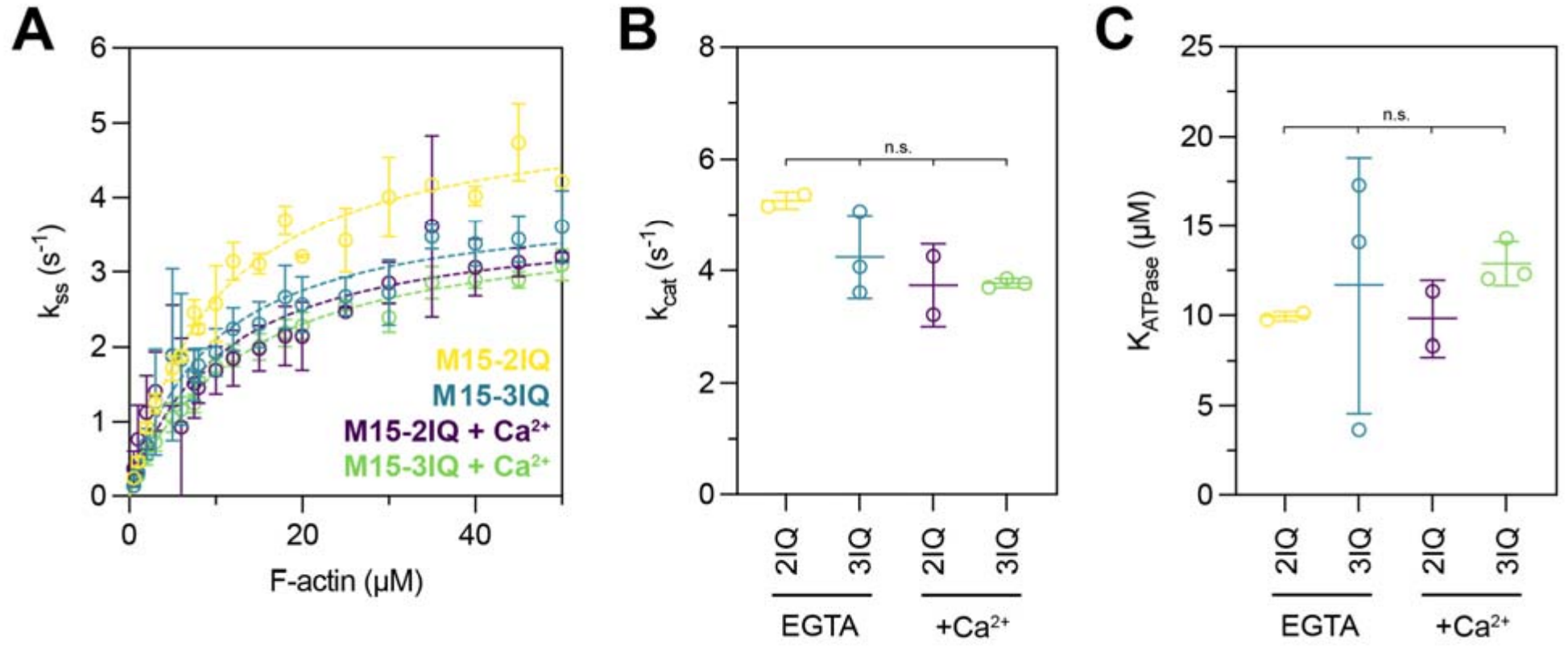
Ca^2+^ does not regulate the ATPase activity of M15-3IQ bound to CETN2. **(A)** Actin-activated steady-state ATPase assay of purified M15-2IQ (with RLC / ELC) and M15-3IQ (with RLC / ELC / CETN2) motor domains, measured using an NADH-coupled assay at 20 °C. Assays were performed with 0.1 mM EGTA, or supplemented with 1 mM CaCl_2_. These proteins utilized wild-type EGFP rather than the mEGFP (A207K) used elsewhere in the manuscript. **(B)** Comparison of the catalytic rate constant (*k_cat_*) measured across multiple experiments. **(C)** Comparison of the apparent affinity for actin (*K*_ATPase)_ measured across multiple experiments. Data are represented as mean ± SD. N = 2 independent experiments for M15-2IQ samples, N = 3 independent experiments for M15-3IQ samples, from 2 independent protein preparations. n.s. = p > 0.05 using a Kruskal-Wallis test.

**Supplemental Figure S2.**
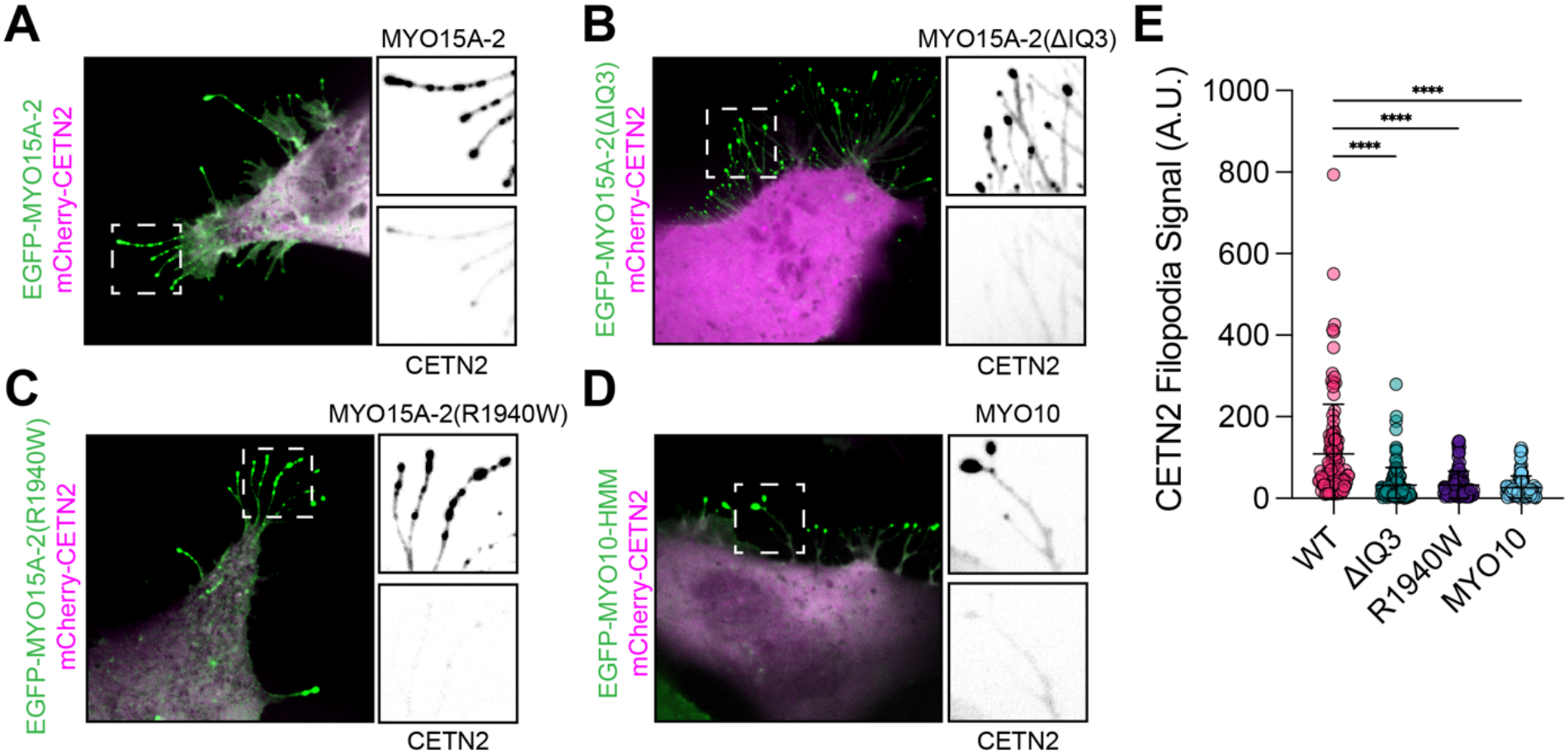
Centrin-2 is trafficked by MYO15A in filopodia. **(A-D)** Representative live-cell images of HEK293 cells co-expressing mCherry-CETN2 (magenta) with EGFP-tagged (green) wild-type MYO15A-2 (A), MYO15A-2(ΔIQ3) (B), MYO15A-2(R1940W) (C), or MYO10 (D). Insets show enlarged filopodia tips and corresponding single-channel images for EGFP and mCherry (inverted LUT). **(E)** Measurement of mCherry-CETN2 at individual filopodia tips. Data are mean ± SD for n = 3 independent transfections (total ∼80-100 filopodia per condition) with statistical significance of ****p < 0.0001 via Kruskal–Wallis test with Dunn’s multiple comparisons). Data represent tips imaged under matched acquisition settings across all conditions. Scale bars, 10 µm (main) and 1 µm (insets).

**Supplemental Figure S3.**
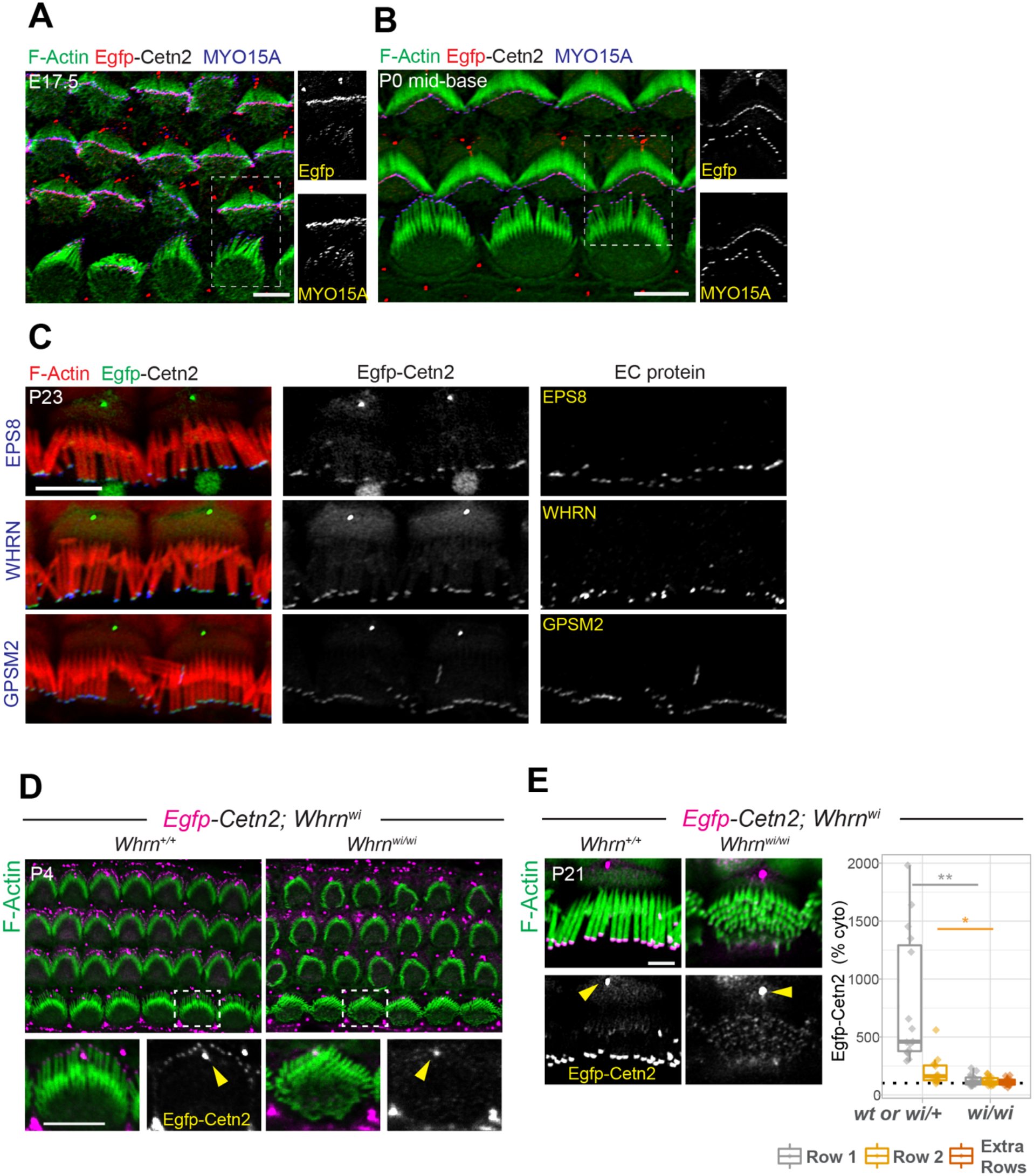
MYO15A concentrates centrin-2 at the stereocilia tip compartment. **(A-B)** Co-labeling of EGFP-CETN2 and MYO15A at the E17.5 cochlear mid-region (A) and P0 cochlear base-mid region (B) in *Egfp-Cetn2* hemizygous transgenics. Individual channels views are shown for the inset. **(C)** Co-labeling of EPS8 (top), WHRN (middle) or GPSM2 (bottom) with EGFP-CETN2 in P23 *Egfp-Cetn2* IHCs. All proteins colocalized at the tip of row 1 stereocilia in mature hair cells. **(D-E)** EGFP-CETN2 localization in *Whrn wi* mutants at P4 (D) and P21 (E). Signal is reduced at stereocilia tips but intact at centrioles (arrowheads) in mutants. (E): Signal at tips as percentage of cytoplasmic signal per row and genotype. n = 15 IHCs (average of 5 stereocilia per row from N = 3 animals per genotype). Points represent individual IHCs and boxplots indicate median, first and third quartiles, minimum and maximum. p-values were calculated using a Welch’s t-test (E) with FDR (Benjamini-Hochberg) correction for multiple comparisons. Scale bars, 5 µm (A-D), 2 µm (E).

**Supplemental Figure S4.**
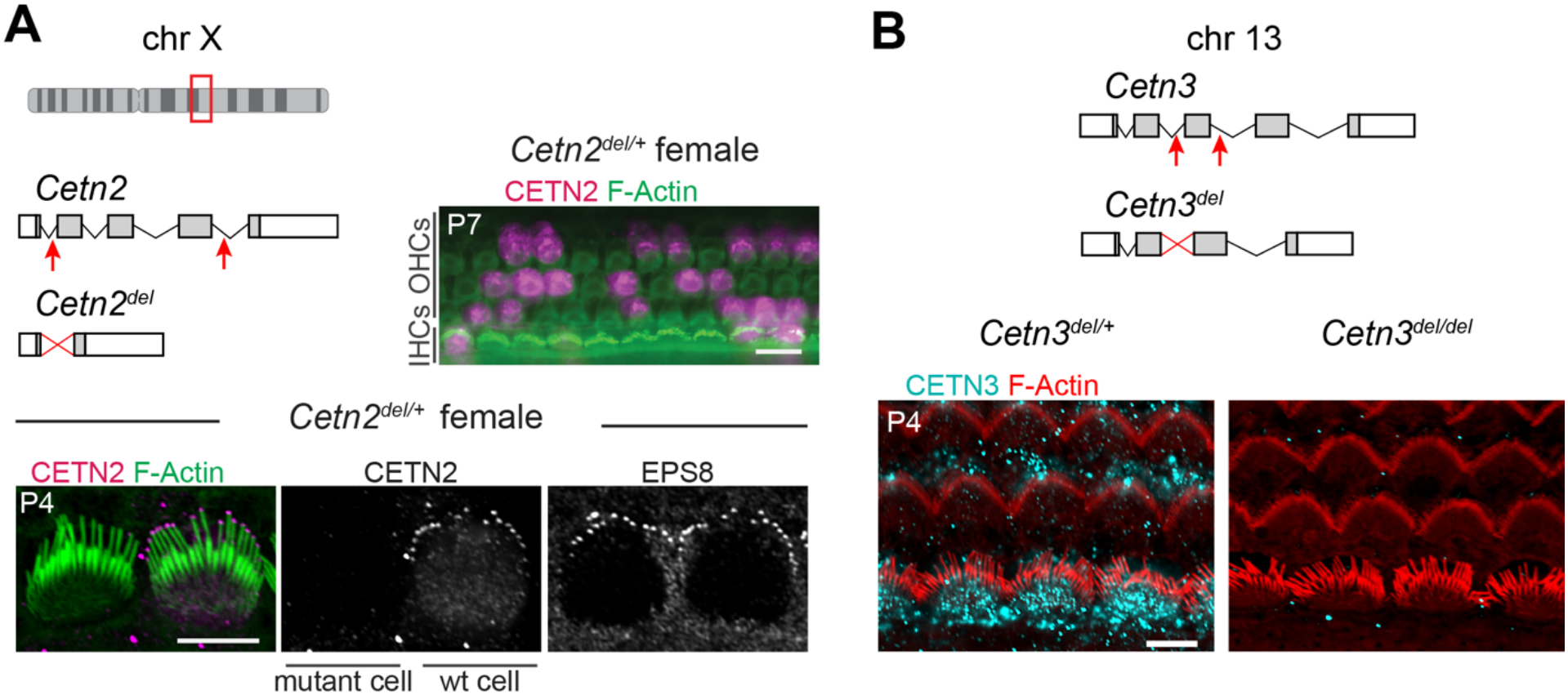
Generation and validation of *Cetn2* and *Cetn3* mouse mutant strains. **(A)** Upper left: Schematic design of *Cetn2* constitutive inactivation. Red arrows denote CRISPR guide targets producing a deletion spanning exons 2-4 on the X chromosome. Upper right: CETN2 immunolabeling of a P7 cochlea in a heterozygote female showing mosaic mutant hair cells due to X-inactivation. Bottom: Co-immunolabeling of CETN2 and EPS8 in a pair of P4 IHCs in a heterozygote female. *Cetn2* inactivation (left) does not visibly alter hair bundle morphology and EPS8 enrichment at stereocilia tips compared to the control cell (right). **(B)** Top: Schematic design of *Cetn3* constitutive inactivation via exon 3 deletion on chromosome 13. Bottom: CETN3 immunolabeling at P4 where signal is absent in mutants. Scale bars, 10 μm (A upper right), 5 μm (A bottom, B).

**Supplemental Figure S5.**
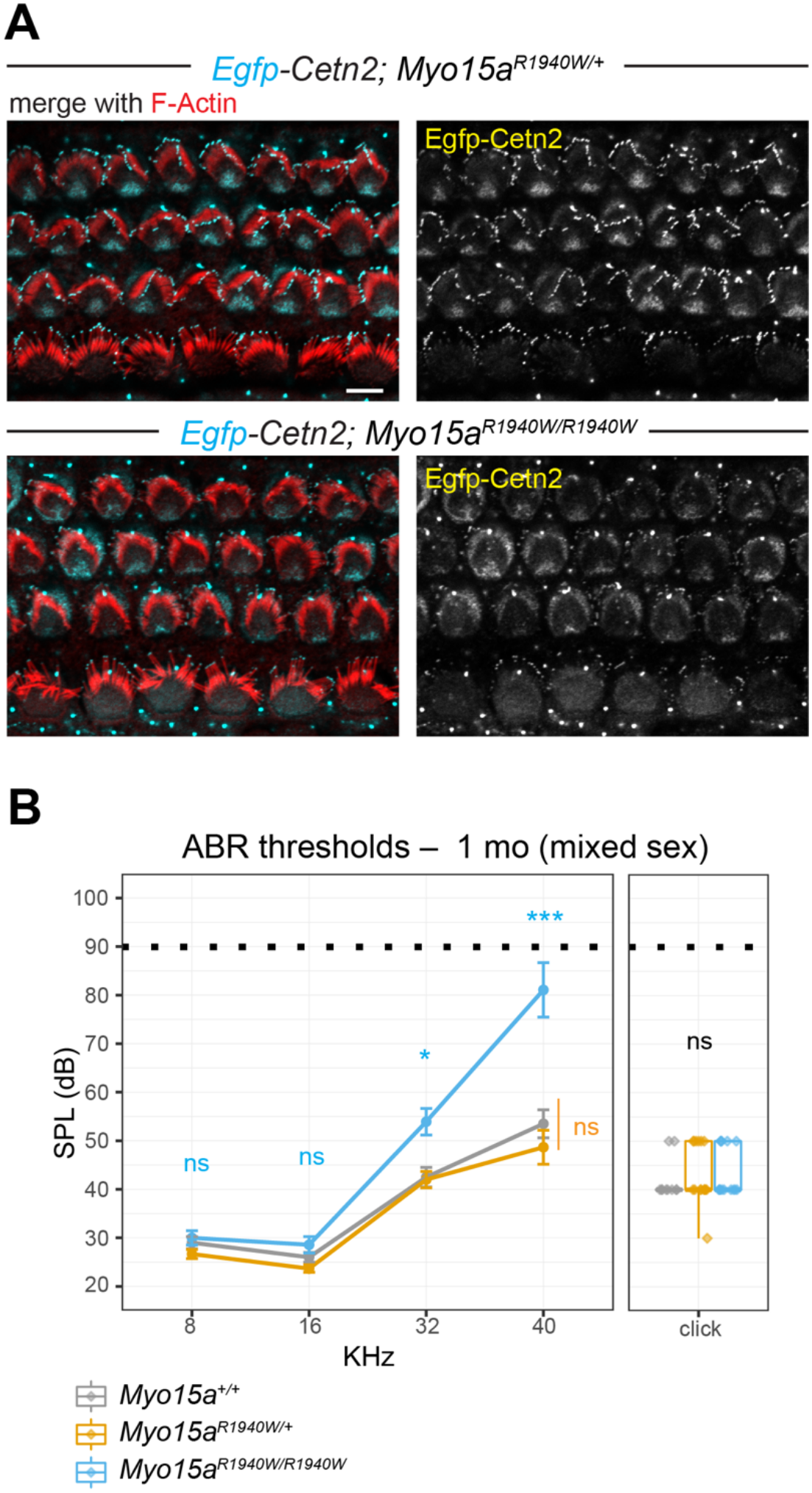
A patient-based variant in the IQ3 motif of MYO15A leads to impaired EGFP-CETN2 enrichment at stereocilia tips and high frequency hearing loss. (A) EGFP-CETN2 localization in *Egfp-Cetn2; Myo15a^R1940W/R1940W^* hair cells (bottom) compared to heterozygote control littermates (top) at P4. EGFP-CETN2 is reduced at stereocilia tips in homozygotes. (B) ABR thresholds from 1-month-old mice measured from 8, 16, 32, 40 kHz pure tones and broadband “click” stimuli for homozygote *R1940W* mutants compared to *wild-type* and heterozygote littermates. Males and females were pooled as three-way ANOVA did not reveal sex as a source of variance. Hearing loss is limited to high frequencies in homozygotes. N = 13 - 16 animals per genotype. Line graphs represent mean ± SE. p-values were calculated by Tukey’s HSD test following significant two-way ANOVA. *** p< 0.001, * p < 0.05, ^ns^ p > 0.05. Scale bar, 5 µm.

**Supplemental Figure S6.**
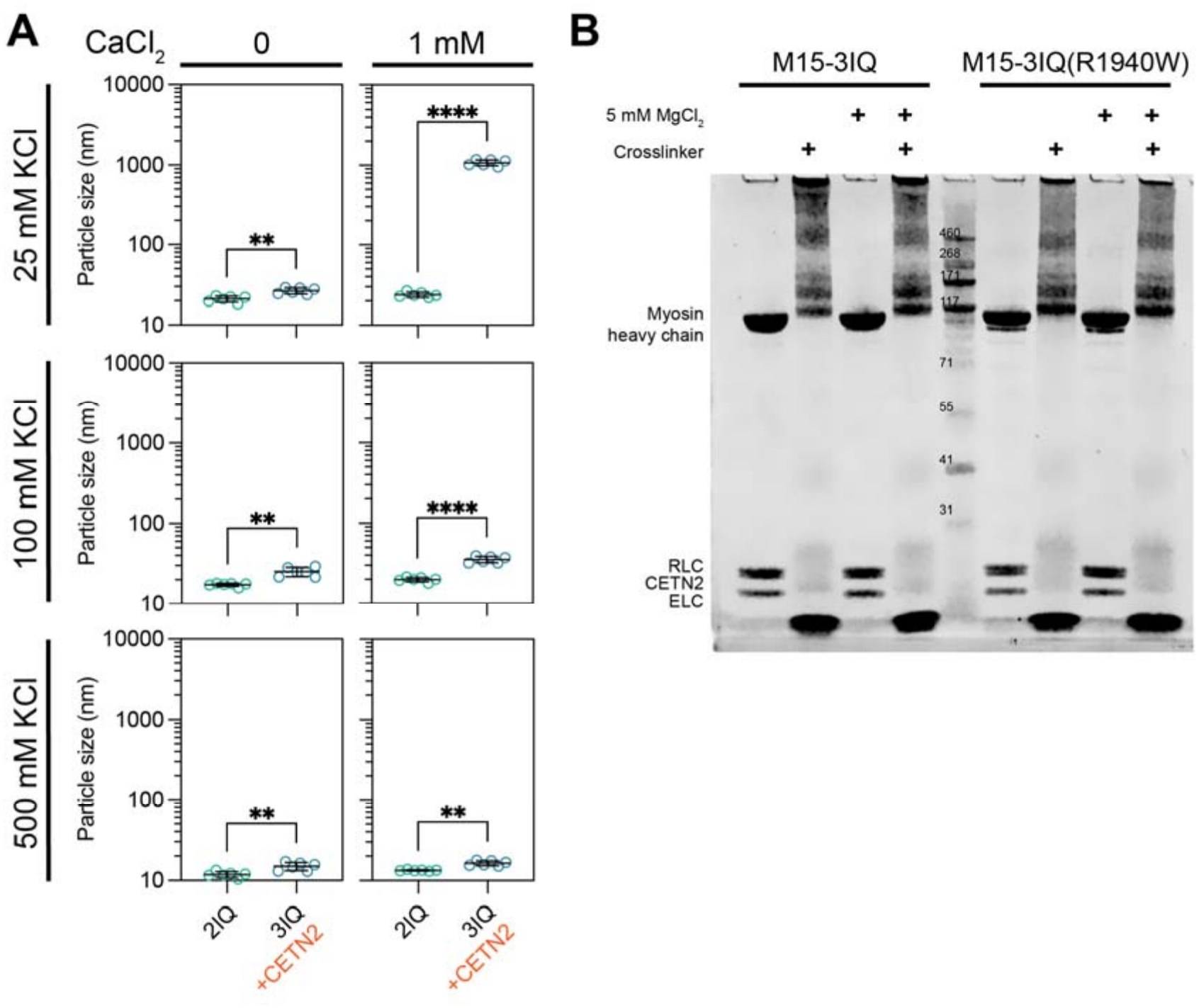
Divalent cations condense MYO15A-3IQ and do not induce dissociation of CETN2. **(A)** Dynamic light scattering (DLS) measurements of purified 1 µM mEGFP-tagged M15-2IQ (with RLC, ELC) and M15-3IQ (with RLC, ELC, + CETN2) motor domains in 0.1 mM EGTA or with 1 mM CaCl_2_, in varying ionic strength buffers at 25 °C. N = 6 replicates, from 2 independent determinations using 2 protein preparations (Welch’s t-test, ** p < 0.01, *** p < 0.001, **** p < 0.001). **(B)** SDS-PAGE analysis (4 – 12% Bis Tris) of purified M15-3IQ and M15-3IQ(R1940W) following crosslinking. Samples were incubated with or without 5 mM MgCl_2_, then crosslinked with 1% glutaraldehyde as indicated. With crosslinking, light chains (including CETN2) do not resolve separately from the myosin heavy chain, indicating their incorporation into high molecular weight species. Data are representative of 2 independent determinations using 2 protein preparations.

## Notes

### Competing Interest Statement

The authors have declared no competing interest.

